# Lean before you leap: posture, stance width, and steering limits in a whole-body *Drosophila* model

**DOI:** 10.64898/2026.12.07.772038

**Authors:** Francisco A. Zabala

**Affiliations:** Google, Sunnyvale, CA, USA

**Keywords:** *Drosophila melanogaster*, escape takeoff, posture-based steering, jump biomechanics, whole-body simulation, ground reaction forces

## Abstract

Facing a looming threat from any direction, fruit flies first shift their center of mass away from danger, then fire a symmetric middle-leg jump that launches them closely along that pre-jump lean direction. Lateral threats isolate this posture-steering mechanism via body lean over stationary middle-leg feet, yet whether symmetric joint torques through articulated kinematics and ground contact reproduce it remains untested in a whole-body dynamic model. Here we simulate ground-to-air lateral escapes in an articulated *Drosophila melanogaster* model driven by bilaterally identical joint torques calibrated at one symmetric stance, indexing each rollout by realized contact stance and inverse-kinematics feasibility. Driving trochanter-femur depression alone yields slow launches with weak steering. Adding bilaterally identical tibia extension raises speed into the biological range and recovers away steering and roughly half of empirical gain across upright intermediate spans, revealing a stance-width gain-stability trade-off before reversing toward the threat beyond three millimeters under synchronous push. Pre-raised wings raise uprightness from 66.0% to 97.9% on matched feasible stances (*n* = 47 per mode). Stimulus-foot friction anchors passive steering, while a sub-millisecond stimulus-leg lead adds an away offset with modest slope lift, overshoots at narrow spans, and abolishes wide-span reversal, separating synchronous from asymmetric escapes.

## 1 Introduction

When a looming predator or shadow approaches a standing fruit fly (*Drosophila melanogaster* ) from any direction, the fly does not simply jump straight up or flee at random. Over tens of milliseconds before liftoff, it adjusts its standing posture to shift its center of mass away from the approaching threat, aiming its body toward an escape trajectory in the opposite hemisphere. How it achieves this postural shift depends on where the threat originates. Faced with a frontal or rear stimulus, the fly steps its middle (mesothoracic, T2) legs forward or backward to reposition its base of support. Faced with a lateral threat, it keeps its middle feet planted on the substrate and leans its body sideways away from the stimulus [1]. Unlike spontaneous voluntary takeoffs, in which flies always elevate their wings well before pushing off for stable flight [2–6], looming-evoked escapes trade stability for speed across two distinct modes [6–10]. Depending on threat urgency, the fly executes either a slower, non-Giant Fiber (non-GF) long-mode escape that retains pre-jump wing elevation to stabilize liftoff, or an ultra-fast Giant Fiber (GF)-mediated short-mode escape that skips wing elevation so leg extension throws the body into the air with the wings still folded [7–10]. Both middle legs then extend explosively within a few milliseconds, propelling the fly off the ground and into flight.

High-speed videography across omnidirectional looming stimuli revealed a striking directional regularity in these escapes [1]. Relative to the visual stimulus angle, flies launch roughly halfway between directly away from the threat and directly forward. Relative to their pre-jump center-of-mass (CoM) angle *γ* over the middle-leg tarsal midpoint, however, flies launch closely along the direction they leaned (*α ≈ γ*, with circularly unwrapped Fig. 2C trajectories giving median *α/γ* = 0.795, 95% CI [0.678, 0.849], origin slope 0.676, CI [0.567, 0.766], and ordinary-least-squares linear fit *α* = 0.70*γ* + +4.6^◦^ with 95% CIs [0.52, 0.89] and [-16.6, +25.4]). Because the Giant Fiber circuit excites the left and right tergotrochanteral jump muscles (TTMs) nearly synchronously through mixed electrical and chemical synapses [11–16], Card and Dickinson proposed a mechanical explanation: pre-jump postural alignment steers the jump passively once a symmetric middle-leg command fires [1, 17–21]. Stationary-foot lateral escapes provide the cleanest test of this hypothesis because directional aiming occurs without repositioning the middle feet. Importantly, Card and Dickinson pooled all looming-evoked escapes in Fig. 2C without classifying trajectories into GF short mode versus non-GF long mode, and the wide intercept CI ([-16.6, +25.4]) shows that those empirical trajectories alone cannot separate multiplicative steering gain from an additive away offset.

**Figure 1:**
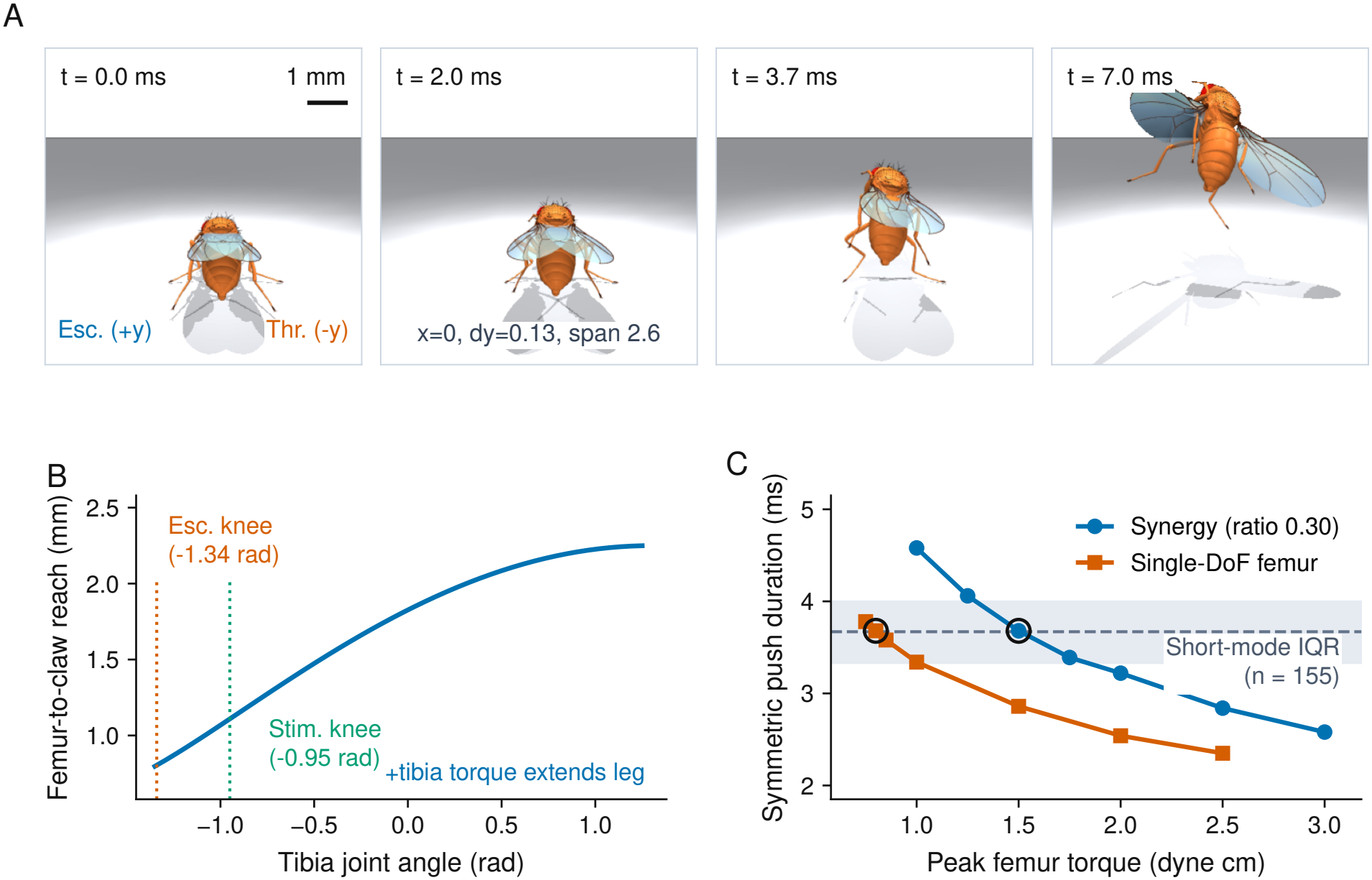
Anatomical whole-body takeoff model and symmetric stance calibration. (A) Rear-view MuJoCo snapshots (*t* = 0.0, 2.0, 3.7, 7.0 ms, drawn 1 mm scale bar in left panel) of an upright lateral escape launched from a 100% IK-feasible Card and Dickinson side-escape stance (*x*_mid_ = 0.00 mm, Δ*y* = 0.13 mm, span 2.60 mm, crouch 0.30 mm, IK error = 0.0001 mm, *µ* = 1.2, *c* = 0) under bilaterally identical two-joint middle-leg synergy (*τ*_pk_ = 1.50 dyne cm, *ρ*_tib_ = 0.30). (B) Femur-to-claw reach across tibia_T2, showing how positive tibia torque straightens the knee from its flexed escape-side (*−*1.34 rad) and stimulus-side (*−*0.95 rad) pre-jump angles. (C) Symmetric no-lean (Δ*y* = 0) leg-push duration versus peak femur torque compared with the empirical control short-mode IQR (shaded, *n* = 155 [63, 64]), with open circles marking frozen calibrated torques.

**Figure 2:**
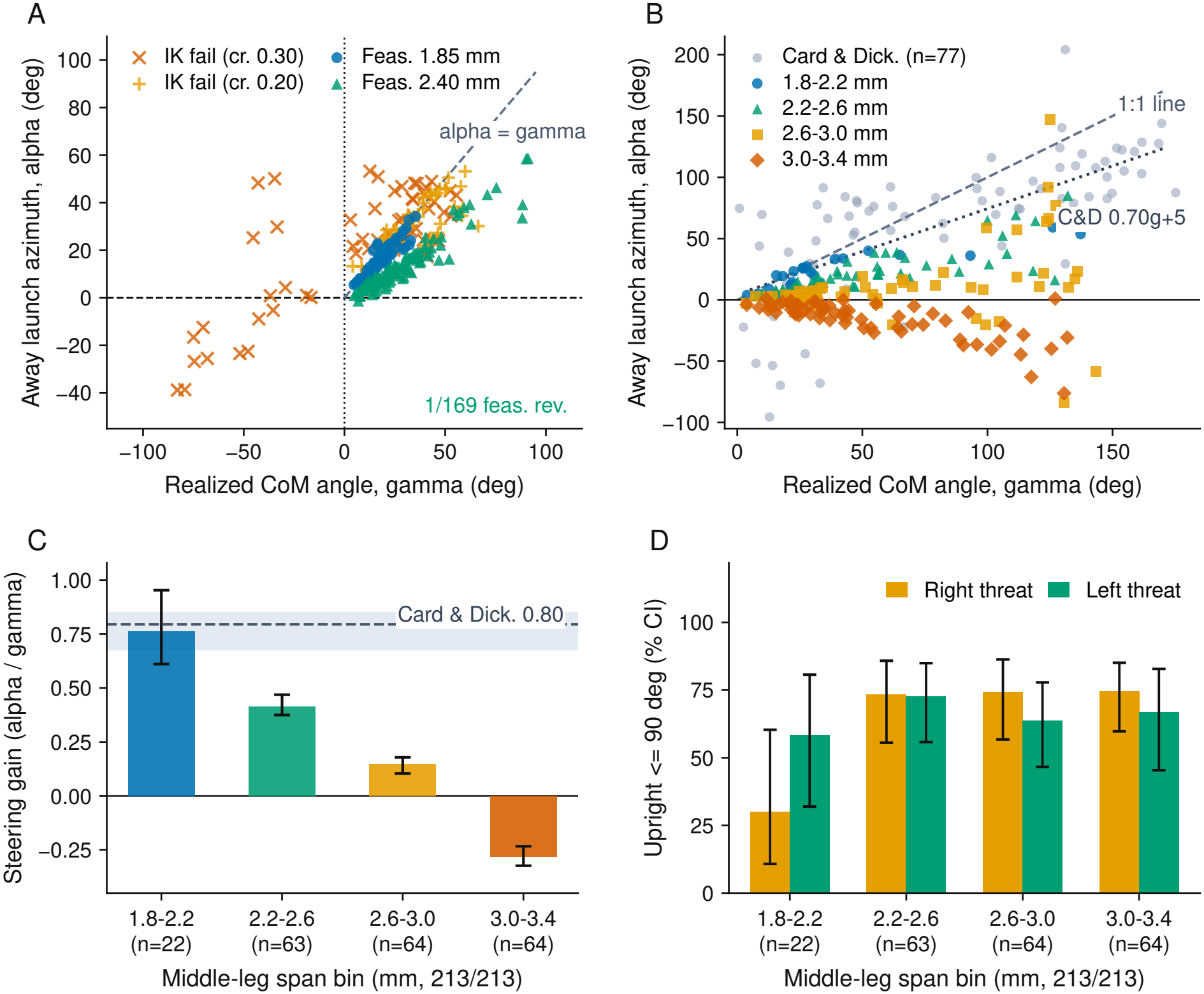
Realized contact-stance re-analysis, empirical-box steering gain, and the stance-width gain-stability trade-off against Card and Dickinson (2008b) [1]. (A) All 288 validation-grid rollouts (crouches 0.20 and 0.30 mm) indexed by realized contact angle *γ*_real_, separating IK-feasible stances (*≤* 0.03 mm, blue circles 1.85 mm, teal triangles 2.40 mm, 1/169 reversing) from IK-infeasible stances (vermilion crosses crouch 0.30 mm, amber pluses crouch 0.20 mm), with the *α* = *γ* identity line labeled. (B) Empirical-box ensemble (213/256 IK-feasible draws strictly inside the digitized 90*^◦^/*270*^◦^* and 45*^◦^/*315*^◦^ ±*1 SD boxes, partitioned into four gapless span bins summing to 22 + 63 + 64 + 64 = 213*/*213) plotted over all *n* = 77 circularly unwrapped Card and Dickinson Fig. 2C trajectories (zero clipped points), with *α* = *γ* (dashed) and empirical OLS fit 0.70*γ* + +4.6*^◦^* (dotted). (C) Median steering gain *α/γ*_real_ (with 10,000-resample bootstrap 95% CIs) across the four gapless span bins versus Card and Dickinson’s empirical gain band (0.795, shaded CI [0.678, 0.849]). (D) Side-separated upright (*≤* 90*^◦^*) survival with Wilson 95% CIs across the same four span bins, showing the trade-off between high narrow-span gain (unstable) and upright intermediate-span steering (roughly half empirical gain).

Testing this posture-steering hypothesis quantitatively requires a whole-body dynamical model that resolves articulated leg kinematics, unilateral Coulomb ground contact, body inertia, and aerodynamic wing damping together. Previous studies illuminated individual pieces of this chain. Point-mass and lumped rigid-body models linked leg placement and thrust lines to jump elevation, azimuth, and pitch [22–26], while high-speed force reconstructions quantified leg and wing loads during takeoff in fruit flies and droneflies [27–29]. Whole-body neuromechanical simulations with ground contact have examined tumbling control in jumping locusts [30, 31] and non-principal-axis spin in spotted lanternfly nymphs [32], and recent anatomical MuJoCo models of adult *Drosophila* capture realistic skeletal geometry, walking, airborne flight, and musculoskeletal limb mechanics [33–36]. However, airborne flight models begin only after liftoff [37–47], and Cartesian leg-thrust formulations that impose a prescribed foot-force vector along a body-to-foot ray risk building steering in by construction rather than allowing it to emerge from joint torques and contact mechanics.

Here we test how much of Card and Dickinson’s empirical posture-driven steering (*α/γ ≈* 0.80) can be recovered by bilaterally identical, joint-level middle-leg torques acting through empirically anchored stationary-T2 lateral-lean postures [1] in the articulated micro-CT flybody *Drosophila* model [35]. We ask four mechanistic questions. First, once every rollout is indexed by its realized force-weighted ground-contact stance and inverse-kinematics (IK) feasibility, what steering gain *α/γ*_real_ and upright stability does synchronous two-joint T2 extension achieve across Card and Dickinson’s empirical pre-jump boxes, and how do gain and stability trade off across middle-leg span? Second, in non-GF long-mode escapes where bilateral TTM timing or recruitment asymmetries are neurally plausible [7, 20], how do sub-millisecond stimulus-leg onset lead, torque amplitude boost, or fixed-footprint coxa twist reshape the *α*(*γ*_real_) intercept, slope, narrow-span behavior, and wide-span reversal across the full empirical-box ensemble? Third, does upright lateral steering require synergistic femur-plus-tibia extension [3–6, 36] over single-degree-of-freedom femur drive or Cartesian coxa-ray actuation on strictly IK-feasible stances, and does it depend on sub-Coulomb stimulus-foot traction rather than asymmetric sliding [6, 48–54]? Fourth, how much of the left-right uprightness gap reflects residual left-right kinematic asymmetry in the published fruitfly.xml model (tested via a symmetrized-model control), and why do liftoff body roll rates remain sensitive to small contact perturbations on strictly feasible stances even when launch direction is tightly invariant?

## 2 Model and Methods

### 2.1 Whole-body anatomical physics model and realized contact-stance indexing

All simulations were performed in MuJoCo 4.0.1 [55, 56] on the unmodified micro-CT skeletal geometry and mass distribution of flybody [35, 57] (total body mass *m* = 1.15 mg, body length 3.10 mm, principal thorax roll inertia *I_xx,_*_0_ = 1.907 *×* 10^−6^ g cm^2^, semi-implicit Euler integration at Δ*t* = 10 *µ*s, 100 ms post-onset flight horizon). Wing fluid forces use the quasi-steady ellipsoid aerodynamic model enabled on both wing fluid geometries (218 Hz wingbeat frequency) with a 5 ms delayed haltere-style proportional-derivative roll and pitch stabilizer active after liftoff [43, 58–62]. To isolate middle-leg mechanics without unmeasured foreleg or hindleg push forces, T1 and T3 legs retract dorsally just before jump onset (*t ∈* [*−*1.5*, −*0.3] ms). We explicitly verify under two-joint synergy that keeping T1 and T3 grounded preserves away steering and upright flight (ESM Table S10). Wing-to-leg self-collisions are excluded following upstream flybody conventions, and peel-release tarsal adhesion actuators are inactive during T2 push-off so ground forces arise purely from unilateral normal contact and Coulomb friction. All 9,850 locked dynamic rollouts execute continuously from pre-jump settling (*−*10 ms) through 100 ms of flight with zero state resets and zero numerical instabilities (0 NaNs). Reproducibility verification confirms bit-exact replay (0.0 max difference) within the reference Linux x86_64 software build (MuJoCo 4.0.1, NumPy 2.5.5, SciPy 1.18.1), while cross-architecture floating-point rounding across platforms stays bounded within *≤* 1^◦^ launch azimuth and *≤* 0.01 m s^−1^ speed.

Because inverse kinematics (IK) under a level-thorax constraint can fail near narrow-span joint limits and cause the body to tilt during pre-jump settling, every rollout records both its stance IK residual (IK error, flagged infeasible when *>* 0.03 mm) and its *realized* pre-jump stance immediately after settling (*t* = 0). Realized T2 contact anchors (**p**_esc_, **p**_stim_) are computed as the normal-force-weighted average of active floor-contact positions on each T2 tarsus/claw chain (rather than nominal claw-site commands), yielding realized midpoint offset *x*_mid,real_, lateral lean Δ*y*_real_, span *s*_real_, realized CoM angle *γ*_real_ = atan2(Δ*y*_real_*, −x*_mid,real_), and settled thorax roll and pitch. Every primary claim is verified on strictly IK-feasible (*≤* 0.03 mm) stances, and every results table reports its exact IK-feasible fraction explicitly. To map geometric reachability directly, we evaluated a 480-point stance grid under both level-thorax IK (0^◦^) and free thorax roll/pitch IK (*±*15^◦^), alongside 48 dynamic sensitivity rollouts (ESM Table S11).

Primary contact simulations use strict upstream elliptic friction-cone settings (contact time constant solref_1_ = 0.2 ms, impratio = 10, 10 noslip iterations, transition width 0.1 mm) with zero artificial Cartesian lateral claw damping (*c* = 0) so that floor penetration stays below 50 *µ*m on stationary stances and tangential traction is governed purely by Coulomb friction *µ*. Softened contact settings (solref_1_ = 0.5 ms, impratio = 1, 3 noslip iterations) and 13 additional distinct solver/cone/friction/damping variants (15 distinct configurations plus one repeated baseline check *×* 2 mirrored threat sides = 32 rollouts) are evaluated on the 100% IK-feasible empirically anchored side-escape stance (*x*_mid_ = 0.00 mm, Δ*y* = 0.13 mm, span 2.60 mm, crouch 0.30 mm, IK error = 0.0001 mm; Electronic Supplementary Material, ESM Table S8 and Fig. S4A), while the legacy compact-stance solver sweep is archived in ESM Table S8.

Inspecting the published fruitfly.xml model geometry reveals a small residual left-right kinematic rigging asymmetry: tibia_T2_right is 10 *µ*m longer than tibia_T2_left with a *∼* 3.1^◦^ joint-frame tilt difference, placing claw_T2_right 33 *µ*m lower, 20 *µ*m wider, and 53 *µ*m anterior to claw_T2_left at identical joint angles. This produces a stance-dependent left-minus-right roll offset (*∼* +48 rad s^−1^ at Δ*y* = 0, median 30 rad s^−1^, IQR 9–55 rad s^−1^ across the 288-rollout validation grid). To separate this model rigging asymmetry from posture mechanics, we built a symmetrized-model control (data/fruitfly_t2_symmetrized.xml) by mirroring the left T2 kinematic chain onto the right (reducing rest claw mirror mismatch 200-fold from 65 *µ*m to 0.33 *µ*m) and re-ran both the 72-rollout stationary slice and the empirical side-escape span sweep (Fig. 6B, ESM Table S12). Per-side (right vs left threat) outcomes are reported explicitly in Figs. 2D, 4A,C, 5C, 6A–C, Table 1, and ESM Tables S2, S5, S7, S8, and S12.

**Figure 3:**
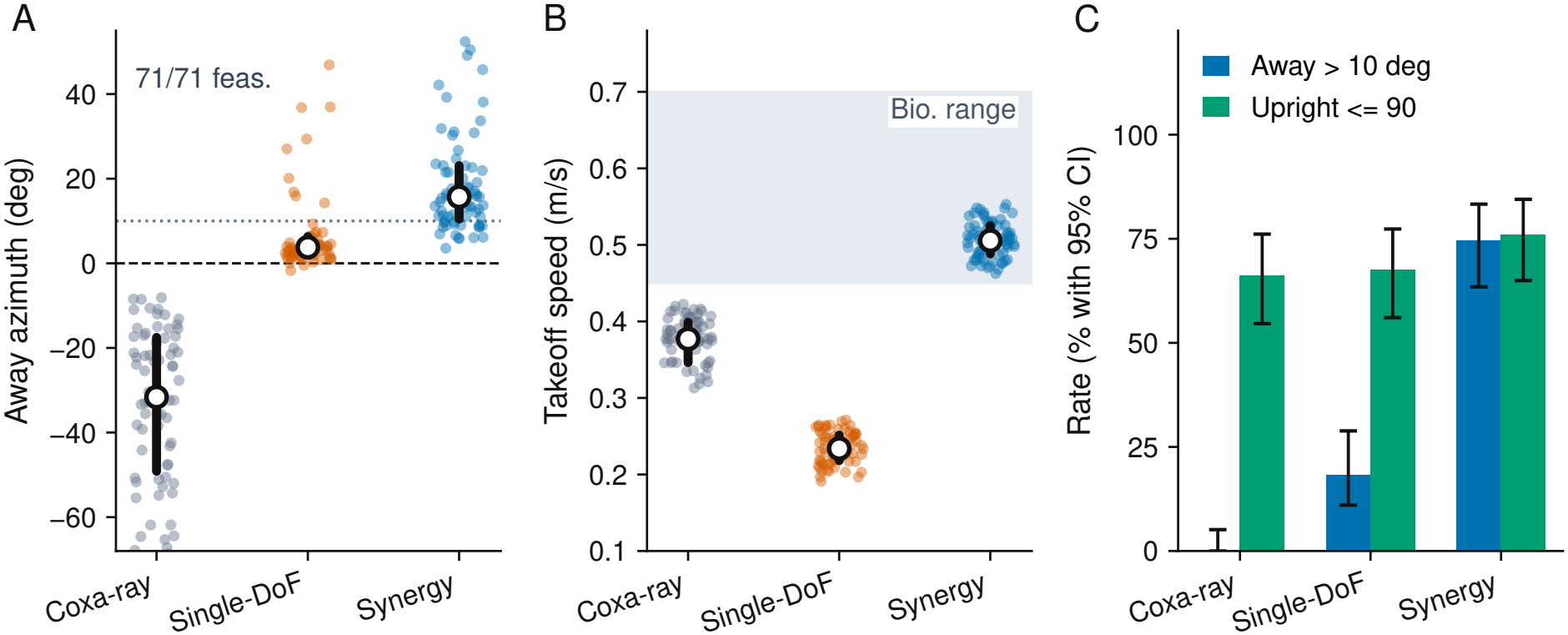
Strictly IK-feasible three-way actuation comparison across empirically anchored stationary-T2 stances (*x*_mid_ *∈ {−*0.30*, −*0.15, 0.00*}* mm, Δ*y ∈ {*0.10, 0.15, 0.20*}* mm, span 2.40–2.60 mm, crouch 0.20–0.30 mm, strict contact, *c* = 0, 100 ms horizon; *n* = 71*/*72 strictly IK-feasible draws per model, ESM Table S13; legacy compact 1.85 mm stagger grids archived in ESM Fig. S5). (A) Away launch azimuth (deg) with individual feasible rollouts, IQRs (thick bars), and medians (open circles; dotted line at +10*^◦^*). (B) Takeoff speed (m s*^−^*^1^) compared against the biological range (0.45–0.70 m s*^−^*^1^, shaded). (C) Away (*>* 10*^◦^*, blue) and 100 ms upright (*≤* 90*^◦^*, teal) rates with Wilson 95% confidence intervals.

**Figure 4:**
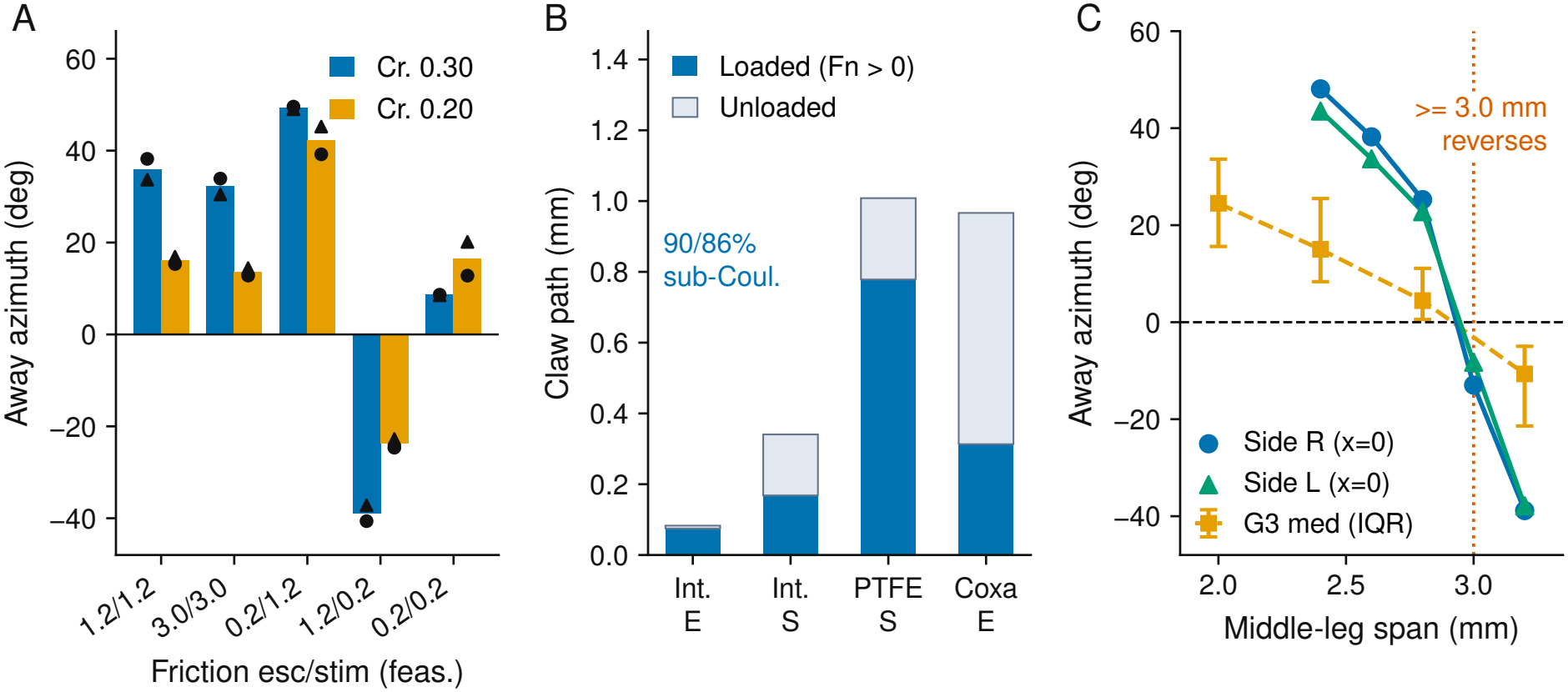
Physical mechanism of emergent away steering under synchronous two-joint synergy on 100% empirically anchored, IK-feasible stances. (A) Independent per-foot friction intervention (*µ*_esc_*/µ*_stim_) on the 100% IK-feasible Card and Dickinson side-escape cell (*x*_mid_= 0.00 mm, Δ*y* = 0.13 mm, span 2.60 mm, IK error = 0.0001 mm, *c* = 0) at crouch 0.30 mm (blue) and crouch 0.20 mm (amber; bars show mean, circles right threat, triangles left threat). (B) 10 *µ*s decomposition of claw tangential path into loaded slip (*F_n_ >* 0) versus unloaded gap travel on the exact same 100% IK-feasible side-escape cell (IK error = 0.0001 mm) for intact two-joint synergy (Int. E/S, 90.1%/85.6% sub-Coulomb), stimulus-foot PTFE (PTFE S), and Cartesian coxa-ray actuation (Coxa E, *c* = 0, 2*/*2 feasible). (C) Side-separated stance-width bifurcation on the 100% IK-feasible Card and Dickinson side-escape stance (*x*_mid_ = 0.00 mm, Δ*y* = 0.13 mm, spans 2.40–3.20 mm, IK error *≤* 0.022 mm; Side R blue circles, Side L teal triangles) overlaid with the four gapless feasible empirical-box span-bin medians and IQRs (amber squares, 213*/*213 feasible; vertical dotted line marks the 3.00 mm synchronous reversal boundary).

**Figure 5:**
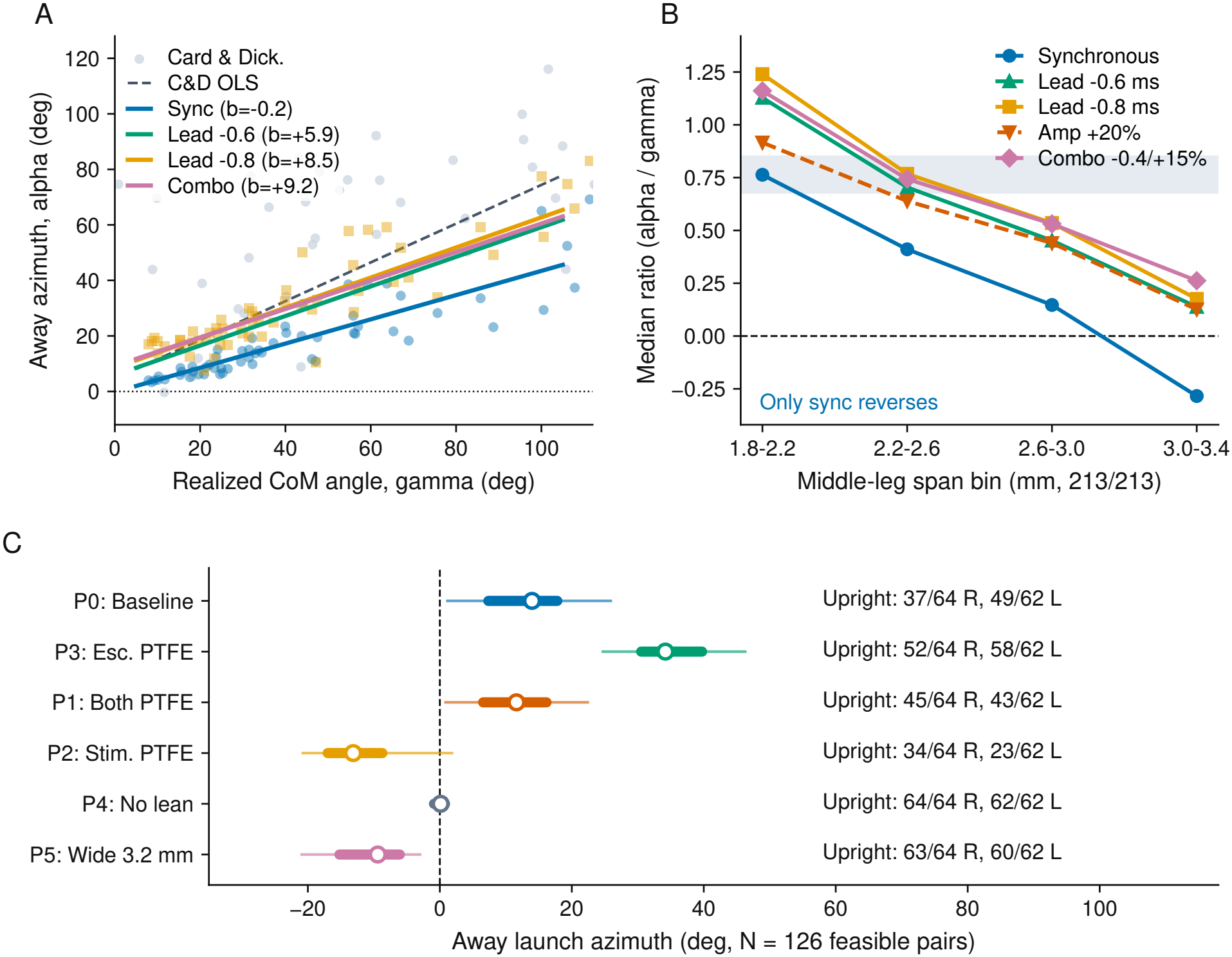
Exact input-paired bilateral asymmetry propagation across all 213 strictly IK-feasible empirical-box draws and paired wet-lab predictions (*c* = 0, 100 ms horizon). (A) Launch azimuth *α* versus realized CoM angle *γ*_real_ at 2.20–2.60 mm span (*n* = 63 feasible draws) comparing synchronous push (*b* = *−*0.2*^◦^*, blue) against stimulus-side TTM lead (*−*0.6 ms teal, *−*0.8 ms amber) and combined *−*0.4 ms + +15% boost (magenta) OLS fit lines over Card and Dickinson Fig. 2C points and OLS fit (gray dashed; ESM Table S15). (B) Median ratio *α/γ*_real_ across all four gapless span bins (213/213 feasible; shaded band marks Card and Dickinson 95% CI [0.678, 0.849]), showing that only synchronous push reverses at *≥* 3.00 mm whereas stimulus-side asymmetry (a candidate long-mode mechanism) overshoots narrow spans and eliminates the wide-span reversal. (C) Empirically anchored, strictly IK-feasible draw-for-draw paired perturbation distributions (*N* = 126 feasible of 128 pairs inside Card and Dickinson’s 45*^◦^/*315*^◦^* box; thick bars IQR, thin bars 5th–95th percentiles, open circles medians, right labels side-separated upright counts R/L).

**Figure 6:**
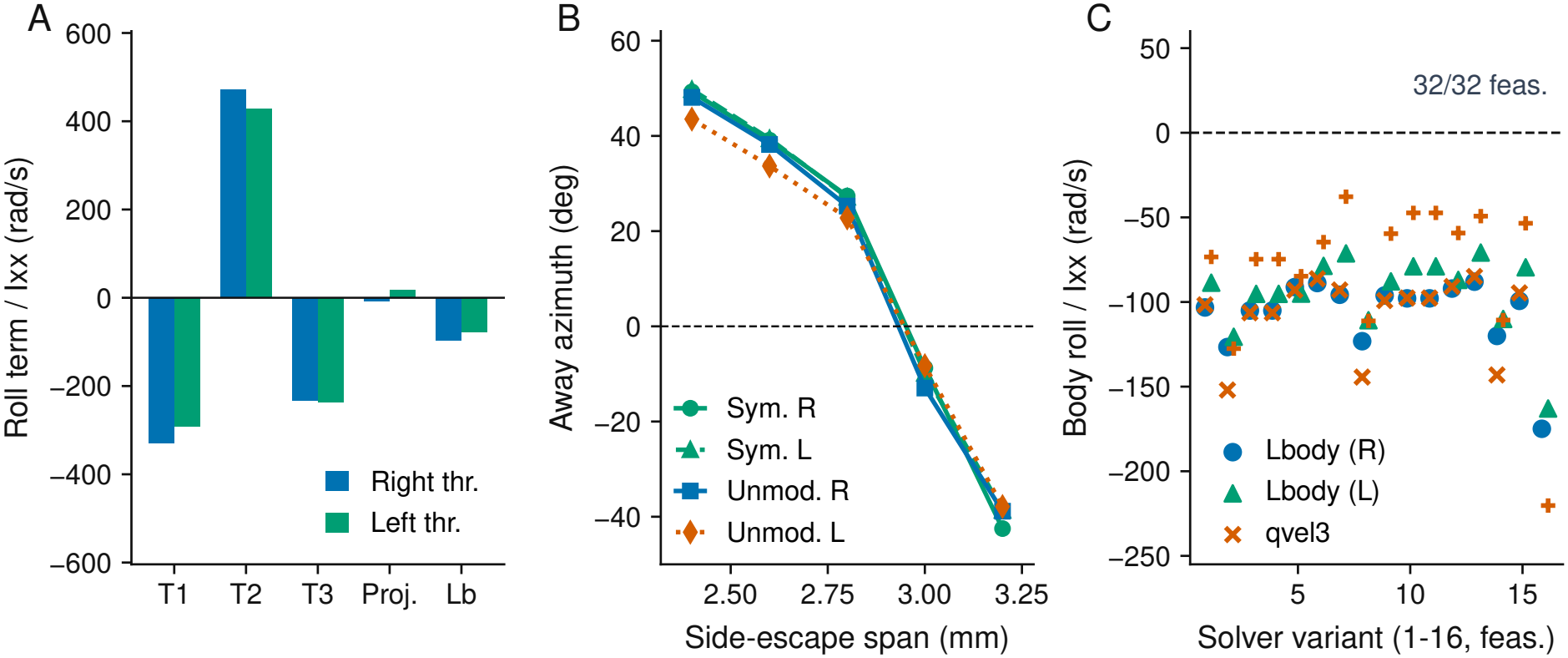
Symmetrized-model control and why liftoff roll rate is unpredictable despite solver-invariant steering on 100% IK-feasible stances. (A) Locked world-frame ground torque terms (*T*_1_ vertical impulse difference, *T*_2_ lateral CoM offset, *T*_3_ lateral tipping), frame projection (Proj.), and net body-frame *L_b_* = *L*_body*,x*_*/I_xx,_*_0_ on the 100% IK-feasible side-escape cell (*x*_mid_ = 0.00 mm, Δ*y* = 0.13 mm, span 2.60 mm, crouch 0.30 mm, IK error = 0.0001 mm) for right threats (blue) and left threats (teal). (B) Symmetrized T2 XML control (Sym. R/L, teal) versus unmodified fruitfly.xml (Unmod. R/L) across Card and Dickinson’s 100% IK-feasible side-escape stances (spans 2.40–3.20 mm), showing *<* 0.5*^◦^* bilateral parity across 2.40–2.80 mm and genuine bilateral upright reversal at 3.00 mm. (C) 100% IK-feasible solver-audit *L*_body*,x*_*/I_xx,_*_0_ (right blue circles, left teal triangles) and thorax roll rate *q*_vel,3_ (crosses) across 16 solver variants *×* 2 sides (32/32 away 11.1*^◦^*–46.9*^◦^*, upright 15/16 R vs 8/16 L, 3D NE closure *≤* 0.639 rad s*^−^*^1^; ESM Table S8).

**Table 1:** Falsifiable wet-lab predictions propagated across strictly IK-feasible draw-for-draw pairs (*N* = 126 of 128 baseline draws with IK error *≤* 0.03 mm; all draws sampled strictly inside Card & Dickinson’s 45*^◦^/*315*^◦^* forward-lateral *±*1 SD box: *x*_mid_ *∈*[*−*0.38*, −*0.05] mm, Δ*y ∈* [0.10, 0.22] mm, span 2.25–2.70 mm, crouch 0.20–0.30 mm; LHS variation *τ*_pk_ *∈* [1.30, 1.75] dyne cm, *ρ*_tib_ *∈* [0.20, 0.45], *µ ∈* [0.85, 1.60], mass 0.90–1.10*×*; strict contact, *c* = 0, 100 ms horizon). Proportions show Wilson 95% CIs beneath; paired contrasts report median Δ*α* (two-sided Wilcoxon *p*) and exact two-sided McNemar *p* for uprightness (*≤* 90*^◦^*).

| Condition | IK<br>feas. | Away > 10°<br>(95% CI) | Azimuth *α*<br>med. (IQR) | Paired Δ*α*<br>(Wilcoxon *p*) | Upright ≤ 90°<br>(R / L) | McNemar<br>*p* | Slip E/S<br>(mm) |
|---|---|---|---|---|---|---|---|
| P0: Intact baseline | 126/126 | 63.5%<br>(55–71) | +14.0°<br>(+7.3, +17.8) | ref. | 68.3%<br>(37/64, 49/62) | ref. | 0.09/0.20 |
| P1: Both feet PTFE | 126/126 | 58.7%<br>(50–67) | +11.6°<br>(+6.6, +16.2) | −2.4°<br>(0.035) | 69.8%<br>(45/64, 43/62) | 0.896 | 0.91/0.69 |
| P2: Stim. foot PTFE | 126/126 | 0.0%<br>(0–3) | −13.1°<br>(−17.0, −8.7) | −24.6°<br>(2.0 × 10<sup>−22</sup>) | 45.2%<br>(34/64, 23/62) | 2.6 × 10<sup>−4</sup> | 0.10/0.82 |
| P3: Esc. foot PTFE | 126/126 | 100.0%<br>(97–100) | +34.2°<br>(+30.5, +39.7) | +23.2°<br>(2.0 × 10<sup>−22</sup>) | 87.3%<br>(52/64, 58/62) | 1.2 × 10<sup>−4</sup> | 0.96/0.12 |
| P4: No-lean (Δ*y* = 0) | 126/126 | 0.0%<br>(0–3) | +0.1°<br>(−0.9, +0.8) | −13.6°<br>(3.2 × 10<sup>−22</sup>) | 100.0%<br>(64/64, 62/62) | 1.8 × 10<sup>−12</sup> | 0.15/0.15 |
| P5: Wide span (3.2 mm) | 126/126 | 0.0%<br>(0–3) | −9.4°<br>(−15.2, −6.1) | −23.2°<br>(2.0 × 10<sup>−22</sup>) | 97.6%<br>(63/64, 60/62) | 7.8 × 10<sup>−10</sup> | 0.15/0.40 |

### 2.2 Emergent joint-level middle-leg actuation, controls, and bilateral asymmetry dose-response

To remove any imposed Cartesian thrust direction, we replaced Jacobian-transpose Cartesian force commands with pure joint-level middle-leg actuation. In the compiled flybody kinematic tree, positive torque on femur_T2_left/right (range [*−*0.15, +2.00] rad) depresses both claws downward and posteriorly, while positive torque on the femur-tibia knee hinge (tibia_T2_left/right, range [*−*1.35, +1.30] rad) straightens the knee from 159^◦^ to 16^◦^ and extends femur-to-claw reach from 0.83 mm to 2.25 mm (Fig. 1B). Throughout, *α* denotes launch azimuth exclusively and *ρ*_tib_ denotes the femur-to-tibia torque coupling ratio.

Three passive actuation models were compared side by side on identical pre-jump stances, with identical bilaterally symmetric twitch envelopes *g*(*u*) = max[0, (sin *πu* + 0.22 sin 3*πu*)*/*0.8779] over *T*_push_ = 5.3 ms (*u* = *t/T*_push_, unit peak):

1. **Two-joint middle-leg synergy (primary emergent model):** A bilaterally identical torque *τ*_fem_(*t*) = *τ*_pk_*g*(*u*) drives femur_T2_left/right while a coupled, bilaterally identical extension torque *τ*_tib_(*t*) = +*ρ*_tib_*τ*_fem_(*t*) drives tibia_T2_left/right. Because the relative torque gain between TTM and the intrinsic mesothoracic tibial extensor (co-activated by the GF pathway [3]) is not directly measured in vivo, we treat *ρ*_tib_ as a physiologically motivated free parameter (*ρ*_tib_ = 0.30 primary, swept across *ρ*_tib_*∈* [0.10, 0.50], with tibia onset delays of 0.5 and 0.7 ms also tested on both feasible 2.60 mm and compact 1.85 mm stances; ESM Tables S10 and S13). Remaining T2 joints hold their settled pre-jump angles via the pre-jump proportional-derivative servo (*k_p_* = 12 dyne cm rad^−1^, *k_d_* = 0.005 dyne cm s rad^−1^), with zero Cartesian thrust vector and *c* = 0.
2. **Single-DoF femur ablation:** Identical to the synergy model except *ρ*_tib_ = 0, driving only femur_T2_left/right while tibia_T2 remains held at its pre-jump angle.
3. **Cartesian coxa-ray reference:** Each T2 claw receives a frozen Cartesian force vector directed from the thorax-coxa joint anchor to the settled claw position, mapped to all seven T2 joints via *J* ^T^*f* (*c* = 0).

To test how biologically plausible bilateral asymmetries (relevant to non-GF long-mode escapes) reshape steering across stances, we first ran a 17-arm dose-response across 24 side-box stances (*x*_mid_ *∈ {−*0.12, 0.00*}* mm, Δ*y ∈ {*0.10, 0.15, 0.20*}* mm, span *∈ {*2.40, 2.60*}* mm, crouch 0.25 mm, both threat sides, 408 rollouts, reported strictly on the 23/24 IK-feasible stances; ESM Table S14): symmetric synchronous baseline, stimulus-leg TTM onset lag (+0.2, +0.4, +0.6 ms), stimulus-leg TTM onset lead (*−*0.2*, −*0.4*, −*0.6*, −*0.8*, −*1.0 ms), bilateral torque amplitude ratio (0.80, 0.90, 1.10, 1.20 stimulus-to-escape), a combined modest stimulus-leg lead (*−*0.4 ms) plus +15% torque boost, and pre-jump coxa promotion/remotion asymmetry (*−*10^◦^, +10^◦^, +15^◦^ at fixed footprints). Because shifting stimulus-leg onset earlier by 0.8 ms moves it slightly earlier relative to the fixed aerodynamic wing schedule, we ran a dedicated wing-schedule shift control on the same 23 feasible stances under the *−*0.8 ms lead arm by delaying both wing-lead and wing-deployment times by +0.8 ms (23 rollouts; ESM Table S14). We then propagated five representative active arms (stimulus-leg lead *−*0.4*, −*0.6*, −*0.8 ms, stimulus-leg torque +20%, and combined *−*0.4 ms lead + +15% boost) alongside the synchronous baseline across all 213 strictly IK-feasible empirical-box draws (1,065 new rollouts; ESM Table S15) to separate multiplicative slope changes from additive azimuth offsets and test stability across every span bin and posture box.

Peak torque *τ*_pk_ was calibrated once at a symmetric, non-leaning stance (Δ*y* = 0, zero anteroposterior stagger, span 1.85 mm, common-mode anteroposterior offset *x*_mid_ = *−*0.43 mm relative to CoM, crouch 0.30 mm, *µ* = 1.2, *c* = 0, IK error = 0.0001 mm) to match the empirical FlyPEZ control short-mode median leg-push duration and elevation [63, 64] (Fig. 1C, ESM Table S1), then frozen for all subsequent simulations. Unit tests (27/27 passing) verify symmetric straight-ahead launch (|azimuth*| <* 2^◦^), realized contact-stance flagging, free-thorax-roll IK, symmetrized-model parity (*<* 1^◦^ azimuth and *<* 5 rad s^−1^ roll difference between mirrored sides), zero torque saturation, and *<* 1.5 rad s^−1^ 3D world-frame Newton–Euler angular momentum closure.

### 2.3 Empirical stance anchoring, FlyPEZ benchmarks, and statistical reporting

To ground pre-jump stance coordinates empirically, we digitized the eight pre-jump (*t*_pre_) center-of-mass cluster means (*±*1 SD, color-coded per the original Fig. 2B legend) from Card and Dickinson (2008b, Fig. 2B), all *n* = 77 individual (*γ, α*) trajectories (Fig. 2C), and their eight target CoM positions (Fig. 3E) [1] (ESM Table S9, exact symmetrized box derivation archived in cd2008_box_derivation.json). Axis-collinear cluster SDs (270^◦^ right and 180^◦^ backward) were verified directly against same-hue scatter points. Card and Dickinson defined the body CoM as the midpoint between the anterior head tip and posterior abdomen tip. Measuring the unmodified flybody mesh shows that the true 3D CoM lies only 10.6 *µ*m anterior to the head-abdomen midpoint (*x*_mid,true_ = *−x*_CD_ *−* 0.0106 mm). Because Card and Dickinson did not report population middle-leg span, we sample (*x*_mid_, Δ*y*) strictly inside their digitized 90^◦^*/*270^◦^ side-stimulus and 45^◦^*/*315^◦^ forward-lateral *±*1 SD boxes and treat middle-leg span (1.80–3.40 mm) as a predicted control variable. All Latin hypercube (LHS) ensembles jointly vary peak torque *τ*_pk_ *∈*[1.30, 1.75] dyne cm, tibia coupling ratio *ρ*_tib_ *∈* [0.20, 0.45], friction *µ ∈* [0.85, 1.60], and body mass 0.90–1.10*×* alongside stance coordinates.

Empirical takeoff kinematics were computed strictly from the functional Giant Fiber control cohort (control_functional_gf, *n* = 281 trials, short mode *n* = 155, long mode *n* = 126) in the open 6 kHz (1*/*6 ms frame quantization) FlyPEZ archive [63–65], excluding Kir2.1-silenced trials (ESM Fig. S1). Short-mode leg-push duration had median 3.67 ms (IQR 3.33–4.00 ms) and launch elevation median 50.1^◦^ (IQR 41.9^◦^–57.3^◦^). Because stimuli in this archive are predominantly frontal (unsigned stimulus angle median 9.0^◦^), all-control |jump azimuth| (*n* = 232, median 128.3^◦^, IQR 88.4^◦^–160.5^◦^) reflects largely backward escapes. Restricting to lateral stimuli (|stimulus*| ∈* [45^◦^, 135^◦^], *n* = 35) yields median |jump azimuth| = 87.0^◦^ (short mode *n* = 17: 87.6^◦^, IQR 71.2^◦^–104.4^◦^, long mode *n* = 18: 80.6^◦^, IQR 57.0^◦^–106.4^◦^).

Loaded tangential slip was defined strictly as the path integral of tangential claw speed while normal force is positive, *s*_loaded_ = ∫*_Fn>_*_0_ ∥*v*_claw_*_,xy_*∥ d*t*, evaluated at every 10 *µ*s timestep alongside unloaded gap travel, contact duty cycle, first contact-loss time, and the fraction of loaded samples at the Coulomb limit (*|F_h_|/F_n_ ≥ µ −* 0.02). Per-foot friction interventions assign independent friction coefficients (*µ*_esc_*, µ*_stim_) directly to escape-side and stimulus-side T2 tarsus and claw geometries (priority 2, condim = 3, with *µ* = 0.2 serving as an idealized low-friction approximation to PTFE), matching uniform-floor runs to *<* 10^−6^ when *µ*_esc_ = *µ*_stim_.

A launch is classified as upright if the fly lifts off and keeps dorsal tilt and pitch excursion *≤* 90^◦^ across the full 100 ms horizon. Steering relative to realized CoM angle is quantified across trajectories with *γ*_real_ *≥* 5^◦^ using three complementary summaries: the median ratio *α/γ*_real_, the ordinary-least-squares (OLS) linear fit with intercept *α* = *kγ*_real_ + *b* (computed on circularly unwrapped Card and Dickinson Fig. 2C trajectories to avoid *±*180^◦^ branch-cut discontinuities), and the zero-intercept origin slope ∑*γ*_real_*α*/∑*γ*^2^_real_, each with 95% confidence intervals from 10,000 percentile bootstrap resamples. All ensemble proportions include Wilson 95% confidence intervals. Paired perturbation contrasts use two-sided Wilcoxon signed-rank tests with normal approximation (continuous metrics) and exact two-sided McNemar binomial tests (binary outcomes) across identical IK-feasible draws.

## 3 Results

### 3.1 Symmetric calibration and the two-joint synergy boost

At the symmetric, non-leaning stance (Δ*y* = 0, span 1.85 mm, crouch 0.30 mm, IK error = 0.0001 mm, 100% IK-feasible), calibrating the two-joint synergy model (*ρ*_tib_ = 0.30) to *τ*_pk_ = 1.5 dyne cm yielded a leg-push duration of 3.68 ms (matching the empirical short-mode median 3.67 ms within the 1*/*6 ms FlyPEZ frame quantization), launch elevation 56^◦^ (inside the empirical IQR 41.9^◦^–57.3^◦^), takeoff speed 0.56 m s^−1^, near-zero azimuth (*|α|* = 0.3^◦^), upright 100 ms flight, and maximum floor penetration 11.2 *µ*m (Fig. 1A,C, ESM Table S1). Matching the same push duration (3.68 ms) with single-DoF femur_T2 drive alone required *τ*_pk_ = 0.80 dyne cm and produced a 2.8-fold slower takeoff (0.20 m s^−1^, elevation 62^◦^) because the locked knee limited vertical leg stroke. Raising single-DoF torque to *τ*_pk_ = 2.5 dyne cm recovered 0.41 m s^−1^ speed but shortened push duration to 2.35 ms.

### 3.2 Realized contact stances, steering gain versus Card and Dickinson, and the span gain-stability trade-off

Digitizing Card and Dickinson’s (2008b) pre-jump (*t*_pre_) CoM distributions places forward escapes (0^◦^) at *x*_mid,true_ = *−*0.34 mm (Δ*y* = 0.02 mm), forward-lateral escapes (45^◦^*/*315^◦^) at mean *x*_mid,true_ = *−*0.22 mm (*±*1 SD box [*−*0.40*, −*0.05] mm) with |Δ*y|* = 0.11 mm (*±*1 SD [0.03, 0.22] mm), and side-stimulus escapes (90^◦^*/*270^◦^) directly over the T2 tarsal line at *x*_mid,true_ = *−*0.01 mm (*±*1 SD [*−*0.17, +0.16] mm) with |Δ*y|* = 0.13 mm (*±*1 SD [0.05, 0.22] mm, ESM Table S9). Across all *n* = 77 circularly unwrapped trajectories in Card and Dickinson Fig. 2C (*n* = 75 with *γ ≥* 5^◦^, pooling all looming-evoked escapes without separating short versus long mode), empirical steering has median ratio *α/γ* = 0.795 (95% CI [0.678, 0.849]), origin slope 0.676 (CI [0.567, 0.766]), and OLS linear fit *α* = 0.70*γ* + +4.6^◦^ (95% CIs [0.52, 0.89] and [-16.6, +25.4]; wide intercept uncertainty shows these data alone cannot separate multiplicative gain from an additive away offset), with median launch azimuth 72.5^◦^ for *γ ∈* [45^◦^, 75^◦^] (*n* = 11).

Re-analyzing the 288-rollout validation grid by *realized* force-weighted contact stance resolves an apparent steering reversal at narrow spans (Fig. 2A). Under level-thorax IK, 119/288 rollouts fail reachability (IK error *>* 0.03 mm), including all 10 narrow-span reversals at crouch 0.30 mm (IK error = 0.106–0.263 mm), where pre-jump settling tilted the fly toward the threat (*γ*_real_ *<* 0, with 10/18 reversing toward the threat and 8/18 still launching away). Restricting to IK-feasible rollouts (169/288), only 1/169 reversed (*−*1.2^◦^ at *x*_mid_ = *−*0.80 mm, Δ*y* = 0.10 mm). Feasible compact (1.85 mm) rollouts reach *γ*_real_ *≤* 35.3^◦^ with median *α/γ*_real_ = 0.91 and maximum azimuth 34.3^◦^ (49.0^◦^ across all 1.85 mm rollouts), while feasible 2.40 mm rollouts span *γ*_real_ up to 91.1^◦^ with median *α/γ*_real_ = 0.47 and maximum azimuth 58.8^◦^. Mapping IK reachability across 480 stances shows that freeing thorax roll and pitch within *±*15^◦^ increases feasibility from 371/480 (77.3%) to 396/480 (82.5%), yet narrow span (1.85 mm) at *x*_mid_ = 0 remains geometrically infeasible under both priors whereas spans 2.40–3.00 mm at Δ*y* = 0.13 mm achieve IK error *≤* 0.022 mm (ESM Table S11). At Card and Dickinson’s exact side-escape mean (*x*_mid_ = 0.00 mm, Δ*y* = 0.13 mm, crouch 0.30 mm), span 2.20 mm is borderline infeasible (IK error = 0.030–0.034 mm) and tumbles, spans 2.40–2.80 mm launch away (+48.1^◦^, +38.2^◦^, +25.3^◦^ on right threats, upright), and span 3.00 mm reverses genuinely toward the threat (IK error = 0.0001 mm: -13.0^◦^ upright on right threat, -8.3^◦^ with tilt 96.8^◦^ on left threat, ESM Table S12 and Movie S2).

Propagating the empirical-box Latin hypercube (*N* = 256 strict rollouts sampled strictly inside the digitized 90^◦^*/*270^◦^ and 45^◦^*/*315^◦^ *±*1 SD boxes, crouch 0.20–0.30 mm, predicted span 1.80–3.40 mm, 213/256 = 83.2% IK-feasible, partitioned into four gapless span bins summing to 22 + 63 + 64 + 64 = 213*/*213; Fig. 2B–D, ESM Table S7) reveals a sharp stance-width trade-off between steering gain and stability:

- **Narrow span** [1.80, 2.20) **mm (***n* = 22): Passive steering gain reaches 0.763 (95% CI [+0.611, +0.953], slope +0.519), approaching Card and Dickinson’s 0.795 benchmark (100.0% away, 86.4% *>* 10^◦^, median +24.5^◦^), but upright survival falls to 45.5% (3/10 right vs 7/12 left, and only 1/7 upright inside the side box).
- **Intermediate upright span** [2.20, 2.60) **mm (***n* = 63): Upright survival rises to 73.0% (CI [61.0, 82.4]) with balanced bilateral stability (22/30 = 73.3% right vs 24/33 = 72.7% left) and 100.0% away launches (65.1% *>* 10^◦^, median +15.0^◦^), while passive steering gain drops to 0.415 (CI [+0.375, +0.469], origin slope +0.433, CI [+0.358, +0.503]), recovering the direction and roughly half of Card and Dickinson’s empirical gain.
- **Transitional span** [2.60, 3.00) **mm (***n* = 64**, closing the former** 2.95**–**3.00 **mm gap):** Steering gain falls to 0.150 (CI [+0.104, +0.179], slope +0.188, 75.0% *>* 0^◦^, 34.4% *>* 10^◦^, 68.8% upright).
- **Wide span** [3.00, 3.40] **mm (***n* = 64): Steering reverses sharply toward the threat with negative gain -0.282 (CI [-0.323, -0.233], slope -0.299, only 2/64 = 3.1% *>* 0^◦^, median -10.7^◦^, 71.9% upright).

### 3.3 Strictly IK-feasible controls distinguish two-joint synergy from single-DoF and Cartesian models

Replicating all five core mechanical controls strictly on IK-feasible empirical-box stances (*x*_mid_ *∈ {−*0.30*, −*0.15, 0.00*}* mm, Δ*y ∈ {*0.10, 0.15, 0.20*}* mm, span 2.40–2.60 mm, crouch 0.20–0.30 mm, strict contact, *c* = 0; *N* = 648 rollouts, ESM Table S13) confirms every qualitative separation without IK contamination. On the strictly IK-feasible three-way comparison (*n* = 71*/*72 feasible draws per model; Fig. 3), two-joint synergy launches away in 100.0% (74.6% *>* 10^◦^, median +15.7^◦^, speed 0.51 m s^−1^, upright 76.1%: 26/36 right vs 28/35 left). Single-DoF femur_T2 torque alone still biases away (95.8% *>* 0^◦^) but produces fourfold weaker steering (only 18.3% *>* 10^◦^, median +3.8^◦^) and slow takeoffs (0.23 m s^−1^, upright 67.6%, ESM Movie S1). Cartesian coxa-ray actuation fails completely on stationary-T2 stances (0.0% away, median -31.6^◦^, launching toward the threat).

On matched strictly IK-feasible stances (*n* = 47*/*48 feasible per mode, *µ* = 1.2), wing deployment strongly governs upright survival while preserving 100% away steering: folded wings tumble on every trial (0/47 = 0.0%), short delayed wings keep 31/47 (66.0%, CI [51.7, 77.8]) upright, and pre-raised long-mode wings raise uprightness to 46/47 (97.9%, CI [88.9, 99.6], exact two-sided McNemar *p* = 6.1 *×* 10^−5^; ESM Fig. S3B and Table S13). Similarly, on 100% IK-feasible 2.60 mm stances (24*/*24 feasible per arm), introducing 0.5 or 0.7 ms tibia extensor onset delays preserves away azimuth (+16.1^◦^, +16.1^◦^, +15.7^◦^) while raising uprightness slightly (14/24 to 16/24 and 17/24), and pre-jump coxa promotion/remotion asymmetry shows signed stability control (*−*10^◦^*/*0^◦^*/* + 10^◦^: upright 41.7% / 58.3% / 79.2% at nearly constant azimuth +16.5^◦^ / +16.1^◦^ / +15.9^◦^; ESM Fig. S3A and Table S13).

For broader parametric context across anteroposterior foot stagger (*∈* [*−*0.8, +0.8] mm), the compact-span (1.85 mm, *x*_mid_ = *−*0.43 mm) 300-cell *×* 2-side factorial grid (archived in ESM Fig. S5 and Table S2, 756/1800 IK-feasible overall and 9/72 on stationary zero stagger) shows the same directional structure: Cartesian coxa-ray actuation tracks stagger monotonically from -53.1^◦^ to +36.4^◦^ while failing on stationary leans (6.9% away), single-DoF femur drive leaves 0.0% upright due to uncompensated away-roll angular momentum (+242 rad s^−1^), and two-joint synergy achieves 100.0% away and 56.9% upright on the stationary column while negative stagger (*−*0.8*, −*0.4 mm, hatched) pushes 61/144 rollouts above 50 *µ*m floor penetration. Grounded-T1/T3 checks confirm that away steering and upright flight do not depend on T1/T3 retraction (+24.5^◦^ grounded vs +22.6^◦^ retracted, 8/8 upright in both; ESM Table S10).

### 3.4 Sub-Coulomb stimulus-foot traction and the stance-width steering bifurcation

Independent per-foot friction interventions on the 100% IK-feasible Card and Dickinson side-escape cell (*x*_mid_ = 0.00 mm, Δ*y* = 0.13 mm, span 2.60 mm, IK error = 0.0001 mm, crouch 0.30 and 0.20 mm, mirrored right/left threats; Fig. 4A,B, ESM Table S13 and Movie S3) confirm that passive away steering is anchored by sub-Coulomb stimulus-foot traction rather than asymmetric sliding. At baseline (*µ* = 1.2*/*1.2, crouch 0.30 mm), both feet maintain high contact duty cycles (95% escape, 91% stimulus), operate predominantly below the Coulomb friction limit (90.1% escape and 85.6% stimulus loaded samples sub-Coulomb), exhibit minimal loaded slip (0.07 mm escape, 0.17 mm stimulus), and launch upright away at +35.9^◦^. Reducing friction solely under the stimulus foot (*µ* = 1.2*/*0.2) increases stimulus-foot loaded slip to 0.78 mm and reverses azimuth sharply toward the threat to -38.9^◦^ (0*/*2 upright; repeating at crouch 0.20 mm from +16.1^◦^ to -23.7^◦^ and on the 100% IK-feasible forward-lateral cell *x*_mid_ = *−*0.20 mm, Δ*y* = 0.16 mm, span 2.40 mm from +19.3^◦^ to -11.3^◦^). Conversely, reducing friction solely under the escape foot (*µ* = 0.2*/*1.2) amplifies away steering to +49.3^◦^ (2*/*2 upright), while bilateral high friction (*µ* = 3.0*/*3.0) preserves strong away launches (+32.2^◦^, 2*/*2 upright). On the 100% IK-feasible Cartesian coxa-ray rollout at the identical side-escape stance (*x*_mid_ = 0.00 mm, Δ*y* = 0.13 mm, span 2.60 mm, crouch 0.30 mm, IK error = 0.0001 mm, *c* = 0), by contrast, escape-claw travel is dominated two-to-one by unloaded airborne bounce (0.65 mm unloaded vs 0.31 mm loaded slip, contact duty 46%, Fig. 4B). Legacy compact-span (1.85 mm) telemetry is archived in ESM Table S5.

Sweeping middle-leg stance width across Card and Dickinson’s exact side-escape stance (*x*_mid_ = 0.00 mm, Δ*y* = 0.13 mm, spans 2.40–3.20 mm, 100% IK-feasible) alongside the four gapless feasible empirical-box bins confirms a clean geometric bifurcation under synchronous bilateral push on both threat sides (Fig. 4C, ESM Table S12; legacy compact-AP sweep in ESM Table S3). At intermediate spans (2.40–2.80 mm), the lateral lean flexes the escape knee while placing the stimulus leg in its high-leverage lateral extension zone (+48.1^◦^ to +25.3^◦^ away on right threats, upright), whereas at wide spans (*≥* 3.00 mm, IK error = 0.0001 mm) the stimulus leg over-extends past its downward thrust cone so the less-extended escape leg dominates horizontal force generation, reversing synchronous launches toward the threat (−13.0^◦^ right / -8.3^◦^ left at 3.00 mm; only 2/64 = 3.1% away across the wide empirical-box bin).

### 3.5 Bilateral leg-timing asymmetries add an away offset, abolish the wide-span reversal, and yield paired wet-lab predictions

Because synchronous passive two-joint extension recovers roughly half of Card and Dickinson’s empirical steering ratio in the upright 2.20–2.60 mm span regime, we first mapped a 17-arm bilateral asymmetry dose-response across 23/24 strictly IK-feasible side-box stances (2.40–2.60 mm span, crouch 0.25 mm; ESM Table S14). On these 23 feasible stances, synchronous push gives median ratio 0.364 (95% CI [0.333, 0.425], median azimuth +18.9^◦^, 22/23 = 95.7% upright). Pre-jump coxa twist at fixed footprints (+10^◦^, +15^◦^) leaves the ratio flat (0.365, 0.368), delaying stimulus-leg onset (+0.2 to +0.6 ms) monotonically suppresses steering down to 0.017, and firing the stimulus-side TTM earlier (*−*0.2 to *−*1.0 ms) or boosting its torque (+10% to +20%) monotonically increases away azimuth (up to 0.742 at *−*1.0 ms, 18/23 upright). Shifting the aerodynamic wing schedule +0.8 ms later alongside the *−*0.8 ms stimulus-leg lead changes launch azimuth by only median -0.50^◦^ (max 0.82^◦^, ratio 0.675, 20/23 upright; ESM Table S14), confirming that the away shift arises from bilateral leg timing rather than relative wing-onset phase.

Propagating five representative active arms (stimulus-leg lead *−*0.4*, −*0.6*, −*0.8 ms, stimulus-leg torque +20%, and combined *−*0.4 ms lead + +15% boost) alongside an exact input-matched synchronous baseline across all 213 strictly IK-feasible empirical-box draws (all six arms run from identical 4-decimal empirical-box coordinates; input-rounding sensitivity versus full-precision LHS is negligible on upright rollouts, median 0.07^◦^, and concentrated in tumbling rollouts, up to 2.1^◦^ baseline and 4.8^◦^ active; Fig. 5A,B, ESM Table S15) reveals how stimulus-side asymmetry (a candidate long-mode mechanism) actually alters the *α*(*γ*_real_) law. At 2.20–2.60 mm (*n* = 63), synchronous push passes near the origin with OLS slope *k* = 0.44 ([0.30, 0.55]) and intercept *b* = *−*0.2^◦^ ([-4.0, +4.2]), giving nearly identical *α/γ*_real_ across forward-lateral (0.41) and side (0.41) boxes. By contrast, a *−*0.6 to *−*0.8 ms stimulus-side TTM lead (or +20% torque boost, or combined *−*0.4 ms + +15% arm) primarily adds a posture-independent away offset of approximately +6^◦^ to +9^◦^ together with a modest slope increase: at *−*0.8 ms lead, *b* = +8.5^◦^ ([+5.0, +12.1]) and *k* = 0.54 ([0.45, 0.63]); for the combined arm, *b* = +9.2^◦^ ([+6.2, +12.3]) and *k* = 0.51 ([0.43, 0.59]; Fig. 5A). That additive offset brings median *α/γ*_real_ at 2.20–2.60 mm to 0.768 ([0.69, 0.88], 84.1% upright) for *−*0.8 ms and 0.743 ([0.68, 0.87], 79.4% upright) for the combined arm, while making *α/γ*_real_ decline with *γ*_real_ (at *−*0.8 ms: forward-lateral 0.88 vs side box 0.71). Across middle-leg span regimes (Fig. 5B), the same away bias causes narrow-span overshoot (1.80–2.20 mm median ratio 1.13 at *−*0.6 ms, 1.24 at *−*0.8 ms, 1.16 combo vs 0.76 synchronous) and abolishes the wide-span (*≥* 3.00 mm) steering reversal: away launches jump from 4.7% (synchronous) to 64.1% (*−*0.6 ms), 76.6% (*−*0.8 ms), 81.2% (+20% torque), and 95.3% (combo), while wide-span side-box uprightness falls from 51.4% to 18.9% (*−*0.8 ms) and 32.4% (combo; transitional 2.60–3.00 mm side-box uprightness also drops from 51.5% to 39.4% at *−*0.8 ms). The wide-span reversal is therefore specifically conditional on synchronous bilateral T2 push.

Testing whether existing mode-classified lateral escapes show a long *>* short shift in the open FlyPEZ control archive [63, 64] (|stimulus*| ∈* [45^◦^, 135^◦^], signed away azimuth away_az_plus1_deg, positive = away hemisphere, with 76–78% of lateral trials positive) reveals no such trend: short-mode escapes (*n* = 17) have median +71.7^◦^ (bootstrap 95% CI [+35.4, +104.4], 76.5% away) versus long-mode escapes (*n* = 18) median +59.6^◦^ (CI [+7.1, +87.0], 77.8% away; two-sided Mann–Whitney *p* = 0.38). Inspecting all 36 MATLAB tables in Zenodo 15137407 confirms that the archive logs whole-fly departure kinematics and event frames without pre-jump T2 tarsal positions or *γ*. With pooled SD 87^◦^ and no posture control, detecting a 15^◦^ mode difference at 80% power requires roughly 529 trials per group (far fewer with posture matching), so these data neither confirm nor refute a candidate long-mode timing asymmetry. Notably, if FlyPEZ lateral short-mode flies adopted Card and Dickinson’s side posture (*γ ≈* 90^◦^), their implied *α/γ ≈* 0.8 would exceed the synchronous model’s *∼* 0.4 (38^◦^–48^◦^ at our anchored 2.40–2.60 mm side stance).

To generate falsifiable predictions strictly on empirically anchored, IK-feasible stances, we propagated five paired perturbations across identical Latin hypercube draws strictly inside Card and Dickinson’s 45^◦^*/*315^◦^ forward-lateral *±*1 SD box (*x*_mid_ *∈* [*−*0.38*, −*0.05] mm, Δ*y ∈* [0.10, 0.22] mm, span 2.25–2.70 mm, crouch 0.20–0.30 mm; *N* = 126 strictly IK-feasible of 128 baseline pairs; Table 1, Fig. 5C). Four perturbations produce large, consistent directional shifts on both threat sides: stimulus-foot low friction (P2) reverses azimuth by -24.6^◦^ (normal-approximation Wilcoxon *p* = 2.0 *×* 10^−22^, away *>* 10^◦^ collapsing from 63.5% to 0.0%, upright falling from 68.3% to 45.2%, exact McNemar *p* = 2.6 *×* 10^−4^), escape-foot low friction (P3) amplifies away azimuth by +23.2^◦^ (*p* = 2.0 *×* 10^−22^, 100.0% *>* 10^◦^, 87.3% upright, *p* = 1.2 *×* 10^−4^), removing lateral lean (P4) centers launches at +0.1^◦^ (100.0% upright, *p* = 1.8 *×* 10^−12^), and widening span to 3.20 mm (P5) reverses launches to -9.4^◦^ (0.0% *>* 10^◦^, 97.6% upright, *p* = 7.8 *×* 10^−10^).

Bilateral low friction (P1) reveals a clear stance-geometry interaction across our suites. On compact narrow spans (1.70–2.15 mm) with larger leans, bilateral PTFE collapses uprightness both overall (51.6% to 4.7%, *p* = 2.3 *×* 10^−16^) and on the strictly IK-feasible subset (8/31 to 1/31, exact McNemar *p* = 0.016). On the side-stimulus stance directly over the T2 line (*x*_mid_ = 0.00 mm, span 2.60 mm, crouch 0.30 mm, Movie S3), bilateral PTFE also tumbles (0*/*2 upright, peak tilt 108^◦^). Across the wider, anteriorly offset forward-lateral stances of Table 1 (*x*_mid_ *∈* [*−*0.38*, −*0.05] mm), however, bilateral PTFE produces only a modest azimuth drop (−2.4^◦^, *p* = 0.035) while preserving uprightness (69.8% vs 68.3%, *p* = 0.896) because symmetric forward-lateral sliding generates smaller roll-tipping moment. Compact posterior reference ensembles (51/256 IK-feasible under strict contact, 245/256 *≤* 50 *µ*m penetration vs 15/128 under softened contact) are archived for completeness in ESM Table S7 and Fig. S4B.

### 3.6 Symmetrized-model control and why liftoff roll rate is not predictable from stance alone

Although launch direction, speed, and elevation are tightly robust under two-joint synergy, body-frame liftoff roll rate (*L*_body*,x*_*/I_xx,_*_0_, away positive) is not predictable from pre-jump stance alone (Fig. 6, ESM Table S8 and Section S3). First, world-frame roll angular momentum is the small residual of large, opposing ground moments on both threat sides: on the 100% IK-feasible side-escape cell (*x*_mid_ = 0.00 mm, Δ*y* = 0.13 mm, span 2.60 mm, crouch 0.30 mm, IK error = 0.0001 mm), lateral CoM offset (*T*_2_) injects +472 rad s^−1^ (right threat) or +429 rad s^−1^ (left threat), which is opposed by sequential vertical impulse (*T*_1_ = *−*330 / -292 rad s^−1^) and lateral ground reaction tipping (*T*_3_ = *−*232 / -237 rad s^−1^), leaving net body-frame roll -98 / -79 rad s^−1^ (Fig. 6A), analogous to non-principal-axis rotational sensitivity in other jumping insects [32]. Second, the residual right-leg kinematic asymmetry in the published fruitfly.xml model introduces a stance-dependent left-minus-right roll offset (median 30 rad s^−1^, IQR 9–55 rad s^−1^ across the 288-rollout grid, shifting right-threat net roll closer to zero on compact stances: +14 vs +96 rad s^−1^ left).

Mirroring the left T2 kinematic chain onto the right in the symmetrized-model control (fruitfly_t2_symmetrized.xml) confirms that this side gap is a model-rigging artifact of the published flybody XML rather than a physical defect of symmetric T2 steering (Fig. 6B, ESM Table S12). On the 72-rollout stationary slice, symmetrizing T2 geometry restores bilateral upright parity (24/36 right vs 25/36 left, versus 14/36 vs 27/36 unmodified), lifts overall uprightness from 56.9% to 68.1% (CI [56.6, 77.7]), and preserves away azimuth (+27.2^◦^ vs +28.0^◦^). On Card and Dickinson’s side-escape stance (*x*_mid_ = 0.00 mm, Δ*y* = 0.13 mm), symmetrized right and left threats agree within *<* 0.5^◦^ across the feasible away-steering spans 2.40–2.80 mm (+49.3^◦^/+49.7^◦^ upright at 2.40 mm), and both sides reverse upright at 3.00 mm (−8.7^◦^/-9.9^◦^, side gap 1.12^◦^, with larger gaps of 1.05^◦^ at borderline infeasible 2.20 mm and 3.85^◦^ at tumbling 3.20 mm). Yet across all 32 contact-solver variants on the 100% IK-feasible empirically anchored side-escape stance (*x*_mid_ = 0.00 mm, Δ*y* = 0.13 mm, span 2.60 mm, crouch 0.30 mm, IK error = 0.0001 mm; 15 distinct configurations plus one repeated baseline check *×* 2 sides), away direction stays 100% invariant (32/32 away, ranging from 11.1^◦^ on pyramidal impratio = 1 to 46.9^◦^ on pyramidal impratio = 10), elevation (79.8^◦^–84.3^◦^), speed (0.52–0.56 m s^−1^), and 3D world-frame Newton–Euler closure (*≤* 0.639 rad s^−1^) remain tightly controlled, whereas overall uprightness (23/32 = 71.9%, CI [54.6, 84.4]) hides a strong bilateral split (right threat 15/16 upright vs left threat 8/16 upright, where left-threat stability depends on friction cone, impratio, and *µ*) and body-frame roll *L*_body*,x*_*/I_xx,_*_0_ still spans *>* 85 rad s^−1^ across solver settings (−175 to -88 rad s^−1^ right, -163 to -71 rad s^−1^ left; Fig. 6C, ESM Table S8 and Fig. S4A; on the legacy compact stance where right-threat roll sits closer to zero, solver shifts flip its sign, ESM Table S8).

## 4 Discussion

Our whole-body dynamic simulations show that bilaterally identical, joint-level middle-leg torques acting through Card and Dickinson’s empirically anchored stationary-T2 lateral-lean postures recover the direction and roughly half of empirical posture-driven lateral steering in the upright span regime, with a mechanical stance-width trade-off between steering gain and stability. Five mechanistic conclusions emerge once Cartesian aiming is removed, stances are indexed by realized contact geometry and IK feasibility, and residual left-right model asymmetry is controlled.

First, **symmetric two-joint middle-leg synergy recovers away steering and about half of empirical posture-driven gain, revealing a stance-width gain-stability trade-off**. Driving trochanter-femur depression alone (femur_T2) with a bilaterally identical torque pulse produces slow launches (0.23 m s^−1^) and fourfold weaker steering (+3.8^◦^ vs +15.7^◦^ on strictly IK-feasible stances), while compact single-DoF takeoffs suffer large uncompensated away-roll angular momentum (*∼* 240 rad s^−1^) that tumbles delayed-wing launches. Co-activating femur-tibia extension (tibia_T2) raises takeoff speed 2.8-fold into the biological range, aligning with neuroanatomical evidence that the Giant Fiber pathway excites both TTM and an intrinsic mesothoracic leg muscle [3–6, 36] and complementing mechanical synchronization in larger jumping insects [30, 66]. Quantifying steering gain *α/γ*_real_ directly against Card and Dickinson’s Fig. 2C trajectories (median 0.795, CI [0.678, 0.849], origin slope 0.676) [1] shows why passive posture steering alone does not tell the whole story: narrow feasible spans (1.80–2.20 mm) approach empirical gain (0.763) but tumble frequently (45.5% upright, only 1/7 in the side box), intermediate spans (2.20–2.60 mm) stabilize upright flight (73.0%, balanced R/L) at roughly half the empirical gain (0.415, slope +0.433), and spans *≥* 3.00 mm reverse sharply toward the threat (−0.282). Pre-raising the wings before jumping (long mode) improves uprightness on matched strictly feasible stances (66.0% to 97.9%, *n* = 47, McNemar *p* = 6.1 *×* 10^−5^), reproducing the latency-versus-stability trade-off between GF short-mode and non-GF long-mode escapes [6, 7, 67, 68].

Second, **stimulus-side TTM onset lead adds an away offset rather than pure proportional gain, separating synchronous push from stimulus-side asymmetry (a candidate long-mode mechanism)**. Propagating bilateral asymmetry across all 213 strictly IK-feasible empirical-box draws shows that a 0.6–0.8 ms stimulus-side TTM lead (or +20% torque boost, or *−*0.4 ms + +15% combination) primarily shifts the *α*(*γ*_real_) intercept by +6^◦^ to +9^◦^ (*b* = +8.5^◦^ at *−*0.8 ms, +9.2^◦^ combo) with only a modest slope increase (*k*: 0.44 to 0.54). That offset lifts median *α/γ*_real_ at 2.20–2.60 mm into Card and Dickinson’s empirical CI (0.768, 84.1% upright at *−*0.8 ms), and wing-schedule shift controls verify the effect originates in leg timing (*−*0.50^◦^ median shift), while fixed-footprint coxa twist leaves steering flat. However, this additive offset overshoots at narrow spans (1.80–2.20 mm ratio 1.24) and abolishes the wide-span (*≥* 3.00 mm) reversal (away launches jumping from 4.7% synchronous to 76.6% at *−*0.8 ms and 95.3% combo, with side-box upright survival falling from 51.4% to 18.9%). Because Card and Dickinson (2008b) pooled short-mode and long-mode escapes in Fig. 2C without classifying escape mode and their OLS fit (*α* = 0.70*γ* + +4.6^◦^, intercept CI [-16.6, +25.4]) cannot distinguish proportional gain from an additive offset, our model separates two candidate regimes [7, 20]. Synchronous push gives *α/γ*_real_ *≈* 0.4, near-zero intercept (*b ≈* 0^◦^), constant ratio across forward-lateral and side boxes, and reversal toward the threat at spans *≥* 3.00 mm. By contrast, stimulus-side asymmetry (a candidate long-mode mechanism) gives *α/γ*_real_ *≈* 0.75 at intermediate spans, positive intercept (*b ≈* +8^◦^), a ratio that falls with *γ*_real_ (0.88 forward-lateral vs 0.71 side box), no wide-span reversal, and elevated wide-span side-box tumbling. Existing mode-classified lateral escapes in FlyPEZ [63, 64] show no long *>* short difference (short +71.7^◦^ vs long +59.6^◦^, Mann–Whitney *p* = 0.38, no posture tracking in Zenodo 15137407, *∼* 529 trials/group needed for 80% power at 15^◦^ without posture), consistent with the remaining half of empirical steering gain lying partly outside the T2 timing axis in asymmetric T1/T3 push-off [28], shear-sensitive tarsal adhesion [48, 51], or compliant muscle-tendon storage [22, 36]. Two direct wet-lab experiments can test this split: collecting high-speed escape datasets that jointly classify short versus long mode alongside pre-jump posture (*γ,* span), and measuring bilateral T2 extension onset timing at *≥* 6 kHz, where a 0.6–0.8 ms lead spans 4–5 frames (or bilateral TTM EMG).

Third, **the wide-span steering reversal is a conditional geometric limit specific to synchronous bilateral push**. Because Card and Dickinson did not report population middle-leg span, our empirical-box ensemble treats span as a predicted control parameter. Under synchronous bilateral T2 torques (GF short mode), feasible spans 2.40–2.80 mm steer away across both the empirical-box ensemble and the exact 90^◦^*/*270^◦^ side-escape stance (reaching +49^◦^ upright at 2.40 mm on the symmetrized model and +38^◦^ upright at 2.60 mm on the unmodified model), whereas widening span to *≥* 3.00 mm reverses launch direction toward the threat with IK error = 0.0001 mm (3.1% away, 71.9% upright). As shown above, introducing a 0.6–0.8 ms stimulus-side lead eliminates this reversal, making wide-span behavior an unambiguous diagnostic of synchronous versus asymmetric T2 drive.

Fourth, **lateral steering relies on sub-Coulomb stimulus-foot traction rather than asymmetric sliding**. On 100% IK-feasible side-escape and forward-lateral stances, both T2 feet operate predominantly below the Coulomb limit (90.1% escape, 85.6% stimulus) with minimal loaded slip (0.07–0.17 mm) and high contact duty cycles (95–91%). Reducing stimulus-foot friction alone reverses steering sharply across both the feasible side-escape cell (+35.9^◦^ to -38.9^◦^) and the feasible forward-lateral paired ensemble (Table 1 P2: -24.6^◦^, *p* = 2.0 *×* 10^−22^), whereas escape-foot low friction amplifies away steering (P3: +23.2^◦^). Bilateral low friction displays a stance-geometry interaction: it induces tumbling on compact high-lean feasible stances (8/31 to 1/31, *p* = 0.016) and on the *x*_mid_ = 0 side-escape stance (Movie S3), matching the empirical link between slipping and tumbling [6, 54], whereas wider anteriorly offset forward-lateral stances resist tumbling (P1: 69.8% upright) because symmetric sliding generates smaller tipping torque.

Fifth, **residual model rigging asymmetry and near-cancellation limit roll-rate predictability**. Mirroring the left T2 chain onto the right removes the 10 *µ*m / 3.1^◦^ fruitfly.xml offset, restoring bilateral upright parity (24/36 vs 25/36) and *<* 0.5^◦^ azimuth parity across 2.40–2.80 mm side-escape spans. Yet because opposing roll impulses (*T*_1_, *T*_2_, *T*_3_) nearly cancel, small contact perturbations still swing body-frame roll by *>* 85 rad s^−1^ across solver settings even on a 100% IK-feasible stance (and flip its sign whenever baseline roll lies near zero). High-speed empirical tests should therefore target the paired predictions in Table 1 (split-substrate and bilateral PTFE, optogenetic no-lean ablation [69, 70], and compact-versus-wide middle-leg span sorting paired with 3D tarsal tracking extending [29]) alongside short-versus-long mode posture stratification and *≥* 6 kHz bilateral T2 onset-timing or TTM EMG measurements, rather than inverse roll-torque estimation.

Several limitations bound these conclusions. Our joint actuators apply simplified torque pulses with a free tibia coupling ratio *ρ*_tib_ rather than Hill-type muscle-tendon dynamics and elastic cuticle storage [22, 31, 36]. Wing aerodynamics are quasi-steady ellipsoids rather than resolved unsteady flows [59–61]. Forelegs and hindlegs (T1/T3) are retracted in primary sweeps (though grounded-T1/T3 synergy checks confirm away steering does not depend on retraction), and shear-sensitive adhesive tarsal pads are approximated by Coulomb friction [48, 49, 51, 53].

## Supporting information

Electronic Supplementary Material (Tables S1-S15, Figures S1-S5)

Movie S1: Two-joint synergy vs single-DoF takeoff

Movie S2: Empirical side-escape wide-span reversal

Movie S3: Independent per-foot friction causality

## Ethics

This work is a purely computational biomechanical simulation study using published behavioral datasets and an open-source anatomical model. No live animal experiments or human subjects were involved, and no ethical approval was required.

## Data accessibility

All simulation code, digitized Card and Dickinson numerical tables (including exact sampling-box derivation), calibration, regime-map, realized-stance, IK-reachability, empirical-box, feasible-control, bilateral-asymmetry dose-response and full-ensemble propagation, wing-schedule shift control, 100% IK-feasible solver-audit, symmetrized-control, and paired datasets (including per-rollout CSVs for all E-series and validation suites), unit tests, figure scripts, structured AI prompt and workflow logs (ESM_AI_Prompt_and_Workflow_Log.md), and Electronic Supplementary Material movies are archived under the Apache-2.0 license on Zenodo [71] (reserved DOI https://doi.org/10.5281/zenodo.24730770; private editorial access link provided at submission) with SHA-256 manifest verification and one-command regeneration (bash reproduce.sh –verify). Open FlyPEZ control data are from Chai et al. [63, 64] (https://doi.org/10.5281/zenodo.15137407), the physics engine is MuJoCo 4.0.1 [55, 56], and the base anatomical model is TuragaLab/flybody (commit d015e9bf) [35, 57].

## Declaration of AI use

Prepared in accordance with Royal Society Publishing’s policy on AI-assisted technologies. Under the author’s direct supervision during October-December 2026, Google Gemini 4 and Anthropic Claude Opus 5.5 were used to review and critique the writing, figures, and tables, perform parameter sweeps, and assemble artifacts into video form. No AI system is listed as an author, and no generative image or synthetic data models were used for any figure or supplementary movie. The author (Francisco A. Zabala) conceived the study, formulated the biomechanical hypotheses, directed all model design and reformulation choices (including replacing Cartesian force vectors with bilaterally identical joint-level two-joint middle-leg torques and adopting realized force-weighted contact-stance indexing), evaluated all physical interpretations and limitations, reviewed and edited the manuscript, and takes sole responsibility for all scientific conclusions, code, data, and figures. All simulation, analysis, and verification scripts are archived under the Apache-2.0 license, and structured prompt and workflow logs are deposited as Electronic Supplementary Material (ESM_AI_Prompt_and_Workflow_Log.md).

## Authors’ contributions

Francisco A. Zabala (ORCID: 0009-0003-4867-6886): conceptualization, methodology, software, validation, formal analysis, investigation, data curation, writing–original draft, writing–review and editing, visualization.

## Acknowledgments

The author thanks the developers of TuragaLab/flybody, MuJoCo, and the open FlyPEZ dataset for making their models and raw behavioral archives publicly accessible.

## References

[1] Gwyneth Card and Michael H. Dickinson. Visually mediated motor planning in the escape response of *Drosophila*. Current Biology, 18(17):1300–1307, 2008. doi: 10.1016/j.cub.2008.07.094.

[2] Werner Nachtigall and Donald M. Wilson. Neuro-muscular control of dipteran flight. Journal of Experimental Biology, 47(1):77–97, 1967. doi: 10.1242/jeb.47.1.77.

[3] James R. Trimarchi and Anne M. Schneiderman. Giant fiber activation of an intrinsic muscle in the mesothoracic leg of *Drosophila melanogaster*. Journal of Experimental Biology, 177(1): 149–167, 1993. doi: 10.1242/jeb.177.1.149.

[4] J. R. Trimarchi and A. M. Schneiderman. Initiation of flight in the unrestrained fly, *Drosophila melanogaster*. Journal of Zoology, 235(2):211–222, 1995. doi: 10.1111/j.1469-7998.1995.tb05138.x.

[5] Nina Zumstein, Oliver Forman, Upendra Nongthomba, John C. Sparrow, and Christopher J. H. Elliott. Distance and force production during jumping in wild-type and mutant *Drosophila melanogaster*. Journal of Experimental Biology, 207(20):3515–3522, 2004. doi: 10.1242/jeb.01181.

[6] Gwyneth Card and Michael Dickinson. Performance trade-offs in the flight initiation of *Drosophila*. Journal of Experimental Biology, 211(3):341–353, 2008. doi: 10.1242/jeb.012682.

[7] Catherine R von Reyn, Patrick Breads, Martin Y Peek, Grace Zhiyu Zheng, W Ryan Williamson, Alyson L Yee, Anthony Leonardo, and Gwyneth M Card. A spike-timing mechanism for action selection. Nature Neuroscience, 17(7):962–970, 2014. doi: 10.1038/nn.3741.

[8] Catherine R. von Reyn, Aljoscha Nern, W. Ryan Williamson, Patrick Breads, Ming Wu, Shigehiro Namiki, and Gwyneth M. Card. Feature integration drives probabilistic behavior in the *Drosophila* escape response. Neuron, 94(6):1190–1204.e6, 2017. doi: 10.1016/j.neuron.2017.05.036.

[9] Nathan C. Klapoetke, Aljoscha Nern, Martin Y. Peek, Edward M. Rogers, Patrick Breads, Gerald M. Rubin, Michael B. Reiser, and Gwyneth M. Card. Ultra-selective looming detection from radial motion opponency. Nature, 551(7679):237–241, 2017. doi: 10.1038/nature24626.

[10] Jan M. Ache, Jason Polsky, Shada Alghailani, Ruchi Parekh, Patrick Breads, Martin Y. Peek, Davi D. Bock, Catherine R. von Reyn, and Gwyneth M. Card. Neural basis for looming size and velocity encoding in the *Drosophila* giant fiber escape pathway. Current Biology, 29(6): 1073–1081.e4, 2019. doi: 10.1016/j.cub.2019.01.079.

[11] M A Tanouye and R J Wyman. Motor outputs of giant nerve fiber in *Drosophila*. Journal of Neurophysiology, 44(2):405–421, 1980. doi: 10.1152/jn.1980.44.2.405.

[12] David G. King and Robert J. Wyman. Anatomy of the giant fibre pathway in *Drosophila*. I. three thoracic components of the pathway. Journal of Neurocytology, 9(6):753–770, 1980. doi: 10.1007/bf01205017.

[13] Jonathan P. Bacon and Nicholas J. Strausfeld. The dipteran ‘giant fibre’ pathway: neurons and signals. Journal of Comparative Physiology A, 158(4):529–548, 1986. doi: 10.1007/bf00603798.

[14] Marcus J. Allen, Tanja A. Godenschwege, Mark A. Tanouye, and Pauline Phelan. Making an escape: Development and function of the *Drosophila* giant fibre system. Seminars in Cell & Developmental Biology, 17(1):31–41, 2006. doi: 10.1016/j.semcdb.2005.11.011.

[15] P Phelan, M Nakagawa, MB Wilkin, KG Moffat, CJ O’Kane, JA Davies, and JP Bacon. Mutations in shaking-b prevent electrical synapse formation in the *Drosophila* giant fiber system. The Journal of Neuroscience, 16(3):1101–1113, 1996. doi: 10.1523/jneurosci.16-03-01101.1996.

[16] Pauline Phelan, L. Ann Goulding, Jennifer L.Y. Tam, Marcus J. Allen, Rebecca J. Dawber, Jane A. Davies, and Jonathan P. Bacon. Molecular mechanism of rectification at identified electrical synapses in the *Drosophila* giant fiber system. Current Biology, 18(24):1955–1960, 2008. doi: 10.1016/j.cub.2008.10.067.

[17] Gwyneth M Card. Escape behaviors in insects. Current Opinion in Neurobiology, 22(2):180–186, 2012. doi: 10.1016/j.conb.2011.12.009.

[18] Martin Y Peek and Gwyneth M Card. Comparative approaches to escape. Current Opinion in Neurobiology, 41:167–173, 2016. doi: 10.1016/j.conb.2016.09.012.

[19] Shigehiro Namiki, Michael H Dickinson, Allan M Wong, Wyatt Korff, and Gwyneth M Card. The functional organization of descending sensory-motor pathways in *Drosophila*. eLife, 7: e34272, 2018. doi: 10.7554/elife.34272.

[20] Mark Dombrovski, Martin Y. Peek, Jin-Yong Park, Andrea Vaccari, Marissa Sumathipala, Carmen Morrow, Patrick Breads, Arthur Zhao, Yerbol Z. Kurmangaliyev, Piero Sanfilippo, Aadil Rehan, Jason Polsky, Shada Alghailani, Emily Tenshaw, Shigehiro Namiki, S. Lawrence Zipursky, and Gwyneth M. Card. Synaptic gradients transform object location to action. Nature, 613(7944):534–542, 2023. doi: 10.1038/s41586-022-05562-8.

[21] Han SJ Cheong, Katharina Eichler, Tomke Stürner, Samuel K Asinof, Andrew S Champion, Elizabeth C Marin, Tess B Oram, Marissa Sumathipala, Lalanti Venkatasubramanian, Shigehiro Namiki, Igor Siwanowicz, Marta Costa, Stuart Berg, Janelia FlyEM Project Team, Gregory SXE Jefferis, and Gwyneth M Card. Organization of circuits linking descending input to motor output in the Drosophila Male Adult Nerve Cord connectome. eLife, 13:RP96084, 2026. doi: 10.7554/elife.96084.

[22] H. C. Bennet-Clark. The energetics of the jump of the locust *Schistocerca gregaria*. Journal of Experimental Biology, 63(1):53–83, 1975. doi: 10.1242/jeb.63.1.53.

[23] G. P. Sutton and M. Burrows. The mechanics of elevation control in locust jumping. Journal of Comparative Physiology A, 194(6):557–563, 2008. doi: 10.1007/s00359-008-0329-z.

[24] G. P. Sutton and M. Burrows. The mechanics of azimuth control in jumping by froghopper insects. Journal of Experimental Biology, 213(9):1406–1416, 2010. doi: 10.1242/jeb.036921.

[25] F.A. Zabala, G.M. Card, E.I. Fontaine, M.H. Dickinson, and R.M. Murray. Flight dynamics and control of evasive maneuvers: The fruit fly’s takeoff. IEEE Transactions on Biomedical Engineering, 56(9):2295–2298, 2009. doi: 10.1109/tbme.2009.2027606.

[26] Wouter G. van Veen, Johan L. van Leeuwen, and Florian T. Muijres. Malaria mosquitoes use leg push-off forces to control body pitch during take-off. Journal of Experimental Zoology Part A: Ecological and Integrative Physiology, 333(1):38–49, 2020. doi: 10.1002/jez.2308.

[27] Mao Wei Chen, Yan Lai Zhang, and Mao Sun. Wing and body motion and aerodynamic and leg forces during take-off in droneflies. Journal of The Royal Society Interface, 10(89):20130808, 2013. doi: 10.1098/rsif.2013.0808.

[28] Mao-Wei Chen and Mao Sun. Wing/body kinematics measurement and force and moment analyses of the takeoff flight of fruitflies. Acta Mechanica Sinica, 30(4):495–506, 2014. doi: 10.1007/s10409-014-0059-0.

[29] Ebraheem I. Fontaine, Francisco Zabala, Michael H. Dickinson, and Joel W. Burdick. Wing and body motion during flight initiation in *Drosophila* revealed by automated visual tracking. Journal of Experimental Biology, 212(9):1307–1323, 2009. doi: 10.1242/jeb.025379.

[30] David Cofer, Gennady Cymbalyuk, William J. Heitler, and Donald H. Edwards. Control of tumbling during the locust jump. Journal of Experimental Biology, 213(19):3378–3387, 2010. doi: 10.1242/jeb.046367.

[31] David Cofer, Gennady Cymbalyuk, William J. Heitler, and Donald H. Edwards. Neuromechanical simulation of the locust jump. Journal of Experimental Biology, 213(7):1060–1068, 2010. doi: 10.1242/jeb.034678.

[32] Chengpei Li, Aaron J. Xu, Eric Beery, S. Tonia Hsieh, and Suzanne Amador Kane. Putting a new spin on insect jumping performance using 3d modeling and computer simulations of spotted lanternfly nymphs. Journal of Experimental Biology, 226(19):jeb246340, 2023. doi: 10.1242/jeb.246340.

[33] Victor Lobato-Rios, Shravan Tata Ramalingasetty, Pembe Gizem Özdil, Jonathan Arreguit, Auke Jan Ijspeert, and Pavan Ramdya. NeuroMechFly, a neuromechanical model of adult *Drosophila melanogaster*. Nature Methods, 19(5):620–627, 2022. doi: 10.1038/s41592-022-01466-7.

[34] Sibo Wang-Chen, Victor Alfred Stimpfling, Thomas Ka Chung Lam, Pembe Gizem Özdil, Louise Genoud, Femke Hurtak, and Pavan Ramdya. NeuroMechFly v2: simulating embodied sensorimotor control in adult *Drosophila*. Nature Methods, 21(12):2353–2362, 2024. doi: 10.1038/s41592-024-02497-y.

[35] Roman Vaxenburg, Igor Siwanowicz, Josh Merel, Alice A. Robie, Carmen Morrow, Guido Novati, Zinovia Stefanidi, Gert-Jan Both, Gwyneth M. Card, Michael B. Reiser, Matthew M. Botvinick, Kristin M. Branson, Yuval Tassa, and Srinivas C. Turaga. Whole-body physics simulation of fruit fly locomotion. Nature, 643(8074):1312–1320, 2025. doi: 10.1038/s41586-025-09029-4.

[36] Pembe Gizem Özdil, Chuanfang Ning, Jasper S. Phelps, Sibo Wang-Chen, Guy Elisha, Alexander Blanke, Auke Ijspeert, and Pavan Ramdya. Musculoskeletal simulation of limb movement biomechanics in Drosophila melanogaster, 2025. URL https://arxiv.org/abs/2509.06426.

[37] Steven N. Fry, Rosalyn Sayaman, and Michael H. Dickinson. The aerodynamics of free-flight maneuvers in *Drosophila*. Science, 300(5618):495–498, 2003. doi: 10.1126/science.1081944.

[38] Mao Sun and Yan Xiong. Dynamic flight stability of a hovering bumblebee. Journal of Experimental Biology, 208(3):447–459, 2005. doi: 10.1242/jeb.01407.

[39] Tyson L. Hedrick, Bo Cheng, and Xinyan Deng. Wingbeat time and the scaling of passive rotational damping in flapping flight. Science, 324(5924):252–255, 2009. doi: 10.1126/science. 1168431.

[40] B. Cheng, S. N. Fry, Q. Huang, and X. Deng. Aerodynamic damping during rapid flight maneuvers in the fruit fly *Drosophila*. Journal of Experimental Biology, 213(4):602–612, 2010. doi: 10.1242/jeb.038778.

[41] Imraan Faruque and J. Sean Humbert. Dipteran insect flight dynamics. Part 2: Lateral-directional motion about hover. Journal of Theoretical Biology, 265(3):306–313, 2010. doi: 10.1016/j.jtbi.2010.05.003.

[42] Leif Ristroph, Attila J. Bergou, Gunnar Ristroph, Katherine Coumes, Gordon J. Berman, John Guckenheimer, Z. Jane Wang, and Itai Cohen. Discovering the flight autostabilizer of fruit flies by inducing aerial stumbles. Proceedings of the National Academy of Sciences, 107(11): 4820–4824, 2010. doi: 10.1073/pnas.1000615107.

[43] Leif Ristroph, Gunnar Ristroph, Svetlana Morozova, Attila J. Bergou, Song Chang, John Guckenheimer, Z. Jane Wang, and Itai Cohen. Active and passive stabilization of body pitch in insect flight. Journal of The Royal Society Interface, 10(85):20130237, 2013. doi: 10.1098/rsif.2013.0237.

[44] Florian T. Muijres, Michael J. Elzinga, Johan M. Melis, and Michael H. Dickinson. Flies evade looming targets by executing rapid visually directed banked turns. Science, 344(6180):172–177, 2014. doi: 10.1126/science.1248955.

[45] Florian T. Muijres, Michael J. Elzinga, Nicole A. Iwasaki, and Michael H. Dickinson. Body saccades of *Drosophila* consist of stereotyped banked turns. Journal of Experimental Biology, 218(6):864–875, 2015. doi: 10.1242/jeb.114280.

[46] Tsevi Beatus, John M. Guckenheimer, and Itai Cohen. Controlling roll perturbations in fruit flies. Journal of The Royal Society Interface, 12(105):20150075, 2015. doi: 10.1098/rsif.2015.0075.

[47] Samuel C. Whitehead, Tsevi Beatus, Luca Canale, and Itai Cohen. Pitch perfect: how fruit flies control their body pitch angle. Journal of Experimental Biology, 218(21):3508–3519, 2015. doi: 10.1242/jeb.122622.

[48] S.N. Gorb. The design of the fly adhesive pad: distal tenent setae are adapted to the delivery of an adhesive secretion. Proceedings of the Royal Society of London. Series B: Biological Sciences, 265(1398):747–752, 1998. doi: 10.1098/rspb.1998.0356.

[49] W. Federle. An integrative study of insect adhesion: Mechanics and wet adhesion of pretarsal pads in ants. Integrative and Comparative Biology, 42(6):1100–1106, 2002. doi: 10.1093/icb/42.6.1100.

[50] Senta Niederegger and Stanislav Gorb. Tarsal movements in flies during leg attachment and detachment on a smooth substrate. Journal of Insect Physiology, 49(6):611–620, 2003. doi: 10.1016/s0022-1910(03)00048-9.

[51] Walter Federle, Werner Baumgartner, and Bert Hölldobler. Biomechanics of ant adhesive pads: frictional forces are rate- and temperature-dependent. Journal of Experimental Biology, 207(1): 67–74, 2004. doi: 10.1242/jeb.00716.

[52] James M. R. Bullock, Patrick Drechsler, and Walter Federle. Comparison of smooth and hairy attachment pads in insects: friction, adhesion and mechanisms for direction-dependence. Journal of Experimental Biology, 211(20):3333–3343, 2008. doi: 10.1242/jeb.020941.

[53] David Labonte and Walter Federle. Scaling and biomechanics of surface attachment in climbing animals. Philosophical Transactions of the Royal Society B: Biological Sciences, 370(1661): 20140027, 2015. doi: 10.1098/rstb.2014.0027.

[54] Christofer J. Clemente, Hanns Hagen Goetzke, James M. R. Bullock, Gregory P. Sutton, Malcolm Burrows, and Walter Federle. Jumping without slipping: leafhoppers (Hemiptera: Cicadellidae) possess special tarsal structures for jumping from smooth surfaces. Journal of The Royal Society Interface, 14(130):20170022, 2017. doi: 10.1098/rsif.2017.0022.

[55] Emanuel Todorov, Tom Erez, and Yuval Tassa. MuJoCo: A physics engine for model-based control. In 2012 IEEE/RSJ International Conference on Intelligent Robots and Systems, pages 5026–5033. IEEE, 2012. doi: 10.1109/iros.2012.6386109.

[56] Google DeepMind. MuJoCo: Multi-joint dynamics with contact, version 4.0.1, 2026. URL https://github.com/google-deepmind/mujoco.

[57] Roman Vaxenburg, Gert-Jan Both, Yuval Tassa, and Zinovia Stefanidi. flybody: MuJoCo fruit fly body model and reinforcement learning tasks (v0.1.0, commit d015e9bf), 2025. URL https://github.com/TuragaLab/flybody.

[58] Michael H. Dickinson. Haltere-mediated equilibrium reflexes of the fruit fly, *Drosophila melanogaster*. Philosophical Transactions of the Royal Society of London. Series B: Biological Sciences, 354(1385):903–916, 1999. doi: 10.1098/rstb.1999.0442.

[59] Michael H. Dickinson, Fritz-Olaf Lehmann, and Sanjay P. Sane. Wing rotation and the aerodynamic basis of insect flight. Science, 284(5422):1954–1960, 1999. doi: 10.1126/science.284.5422.1954.

[60] Sanjay P. Sane. The aerodynamics of insect flight. Journal of Experimental Biology, 206(23): 4191–4208, 2003. doi: 10.1242/jeb.00663.

[61] Z. Jane Wang. Dissecting insect flight. Annual Review of Fluid Mechanics, 37(1):183–210, 2005. doi: 10.1146/annurev.fluid.36.050802.121940.

[62] Bradley H. Dickerson, Alysha M. de Souza, Ainul Huda, and Michael H. Dickinson. Flies regulate wing motion via active control of a dual-function gyroscope. Current Biology, 29(20): 3517–3524.e3, 2019. doi: 10.1016/j.cub.2019.08.065.

[63] Cynthia M. Chai, Carmen M. Morrow, Dhyey D. Parikh, Catherine R. Von Reyn, Anthony Leonardo, and Gwyneth M. Card. Shorter-duration escapes driven by *Drosophila* giant interneurons promote survival during predation. Proceedings of the Royal Society B: Biological Sciences, 292(2047):20241724, 2025. doi: 10.1098/rspb.2024.1724.

[64] Cynthia M. Chai, Carmen M. Morrow, Dhyey D. Parikh, Catherine R. Von Reyn, Anthony Leonardo, and Gwyneth M. Card. gmcard/Chai_et_al_2025_ProcB: Chai_et_al_2025_ProcB (v1.0.0), 2025. URL 10.5281/zenodo.15137407.

[65] W. Ryan Williamson, Martin Y. Peek, Patrick Breads, Brian Coop, and Gwyneth M. Card. Tools for rapid high-resolution behavioral phenotyping of automatically isolated *Drosophila*. Cell Reports, 25(6):1636–1649.e5, 2018. doi: 10.1016/j.celrep.2018.10.048.

[66] Malcolm Burrows and Gregory Sutton. Interacting gears synchronize propulsive leg movements in a jumping insect. Science, 341(6151):1254–1256, 2013. doi: 10.1126/science.1240284.

[67] Sarah Hammond and Michael O’Shea. Escape flight initiation in the fly. Journal of Comparative Physiology A, 193(4):471–476, 2007. doi: 10.1007/s00359-006-0203-9.

[68] Haleh Fotowat, Amir Fayyazuddin, Hugo J. Bellen, and Fabrizio Gabbiani. A novel neuronal pathway for visually guided escape in *Drosophila melanogaster*. Journal of Neurophysiology, 102(2):875–885, 2009. doi: 10.1152/jn.00073.2009.

[69] Susana Q. Lima and Gero Miesenböck. Remote control of behavior through genetically targeted photostimulation of neurons. Cell, 121(1):141–152, 2005. doi: 10.1016/j.cell.2005.02.004.

[70] Nathan C Klapoetke, Yasunobu Murata, Sung Soo Kim, Stefan R Pulver, Amanda Birdsey-Benson, Yong Ku Cho, Tania K Morimoto, Amy S Chuong, Eric J Carpenter, Zhijian Tian, Jun Wang, Yinlong Xie, Zhixiang Yan, Yong Zhang, Brian Y Chow, Barbara Surek, Michael Melkonian, Vivek Jayaraman, Martha Constantine-Paton, Gane Ka-Shu Wong, and Edward S Boyden. Independent optical excitation of distinct neural populations. Nature Methods, 11(3): 338–346, 2014. doi: 10.1038/nmeth.2836.

[71] Francisco A. Zabala. Lean before you leap: posture, stance width, and steering limits in a whole-body Drosophila model: Reproducibility package (v13-minor-rev-complete), 2026. URL 10.5281/zenodo.24730770.

