## Supplementary material for "Lean before you leap: posture, stance width, and steering limits in a whole-body *Drosophila* model": Electronic Supplementary Material (Tables S1-S15, Figures S1-S5)


Francisco A. Zabala[1]

[1]Google, Sunnyvale, CA, USA


#### S1 Empirical FlyPEZ control cohort re-analysis and Card & Dickinson digitization

All empirical kinematic benchmarks were extracted strictly from the functional Giant Fiber control genotypes (`control_functional_gf`, $n = 281$ trials, short mode $n = 155$, long mode $n = 126$) in the open 6 kHz (1/6 ms frame quantization) FlyPEZ archive [1, 2] out of 587 total archived trials (excluding Kir2.1-silenced and unassigned driver cohorts). Because stimuli in this archive are predominantly frontal (unsigned stimulus angle median $9.0^\circ$), Fig. S1C restricts the jump-azimuth histogram to lateral stimuli ($|\text{stimulus}| \in [45^\circ, 135^\circ]$, $n = 35$: short mode $n = 17$, median $87.6^\circ$, long mode $n = 18$, median $80.6^\circ$). Table S9 tabulates the digitized pre-jump ($t_{\text{pre}}$) center-of-mass clusters from Card and Dickinson (2008b, Fig. 2B, sector color key per their Fig. 2B legend) [3] converted to the unmodified `flybody` true 3D CoM frame ($+10.6\,\mu\text{m}$ offset from head-abdomen midpoint on body length 3.10 mm), with axis-collinear cluster SDs ($270^\circ$ right and $180^\circ$ backward) verified directly against same-hue scatter points and exact symmetrized sampling-box bounds archived in `cd2008_box_derivation.json`.

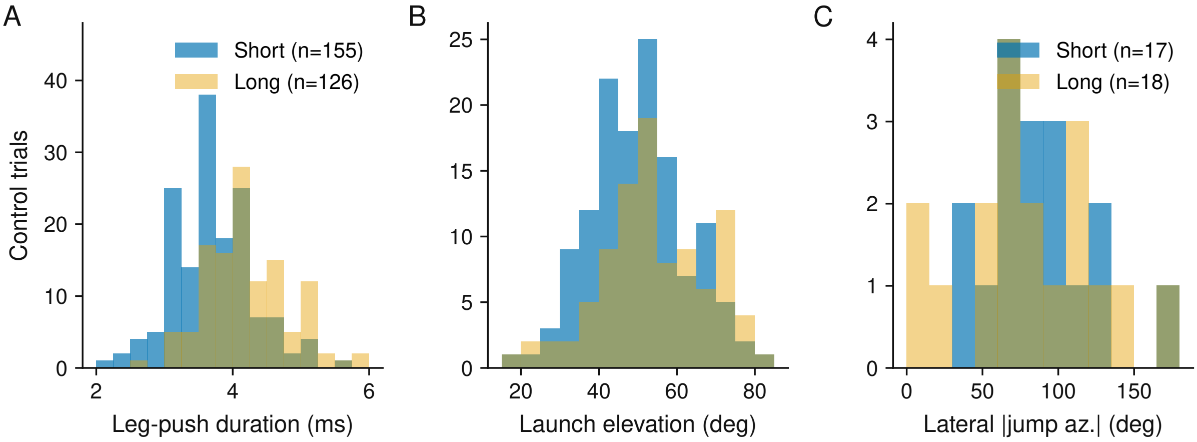


**Figure S1:** Empirical takeoff distributions from the functional Giant Fiber control cohort only ($n = 281$: short mode $n = 155$, long mode $n = 126$ [1, 2]). (A) Leg-push duration. (B) Launch elevation. (C) Unsigned jump azimuth magnitude $|\text{jump azimuth}|$ for the lateral-stimulus subset ($|\text{stimulus}| \in [45^\circ, 135^\circ]$, $n = 35$: short $n = 17$, long $n = 18$).

### S2 Regime details, strictly IK-feasible control replications, bilateral asymmetry dose-response, and symmetrized-model control

Fig. S2 details the compact-span (1.85 mm) stationary-lean crouch-by-lean regime maps and the tibia-coupling plateau ($\rho_{\text{tib}} \in [0.00, 0.50]$) under two-joint synergy. Fig. S3 presents the strictly IK-feasible pre-jump middle-leg coxa angle asymmetry sweep (24/24 feasible at span 2.60 mm) and the strictly IK-feasible matched wing-mode contrast quoted in the Abstract (47/48 feasible, folded vs short delayed vs long pre-raised at $\mu = 1.2$, McNemar short vs long $p = 6.1 \times 10^{-5}$). Fig. S5 archives the legacy compact-span (1.85 mm, $x_{\text{mid}} = -0.43$ mm) 300-cell × 2-side factorial regime maps across anteroposterior foot stagger (756/1800 IK-feasible overall, 9/72 zero-stagger feasible), which were moved to ESM so that Main Fig. 3 presents the 100% strictly IK-feasible (71/71) three-way comparison. Table S10 summarizes compact-span physiological sensitivities (tibia onset delay, extended $\rho_{\text{tib}} \in [0.10, 0.50]$, and grounded vs retracted T1/T3 legs). Table S11 documents level-thorax versus free thorax roll/pitch ($\pm 15^\circ$) IK reachability. Table S12 reports the symmetrized T2 XML control (`data/fruitfly_t2_symmetrized.xml`) against the unmodified `fruitfly.xml` model. Table S13 compiles all five strictly IK-feasible empirical-box core control replications ($N = 648$ rollouts), Table S14 tabulates the 17-arm bilateral asymmetry dose-response across strictly IK-feasible side-box stances ($N = 408$ rollouts, 23/24 feasible) together with the +0.8 ms wing-schedule shift control (23/23 feasible), and Table S15 propagates five active arms plus the exact 4-decimal input-paired synchronous baseline across all 213 strictly IK-feasible empirical-box draws (213 paired synchronous + 1,065 active rollouts) with OLS slope $k$, intercept $b$, median ratio, uprightness, and away rates per span bin and posture box.

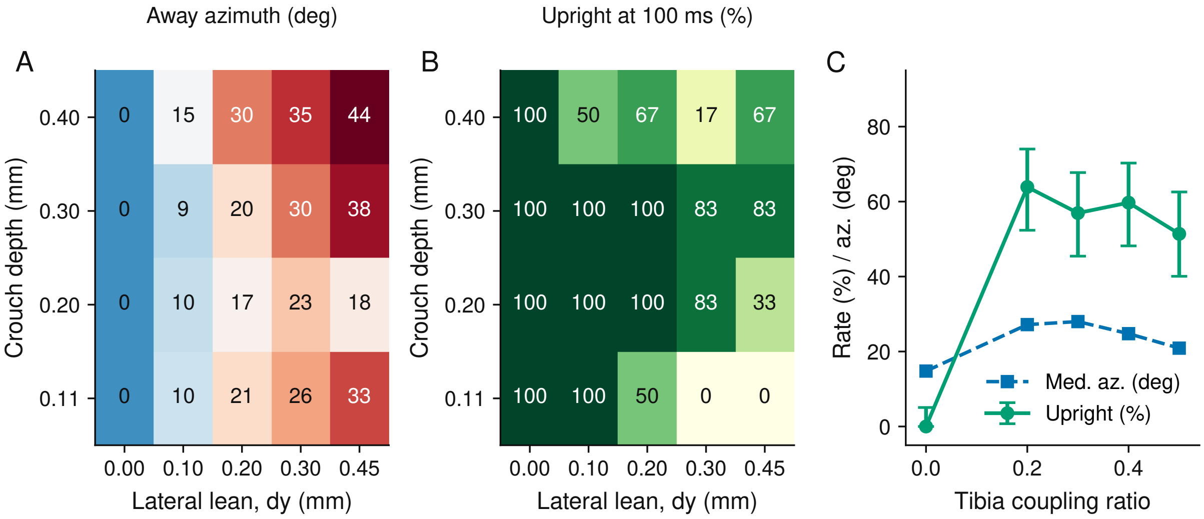


**Figure S2:** Compact-span (1.85 mm, $x_{\text{mid}} = -0.43$ mm) stationary-lean (0 mm stagger) performance under two-joint synergy ($c = 0$, strict contact, 100 ms horizon). (A) Median away azimuth (deg) across crouch depth and lateral lean ($n = 6$ per cell across three $\mu$ values and both threat sides). (B) Corresponding 100 ms upright percentage. (C) Upright percentage (with Wilson 95% CIs) and median away azimuth across tibia-coupling ratios $\rho_{\text{tib}} \in [0.00, 0.50]$ ($\Delta y \geq 0.20$ mm, $n = 72$ per ratio).

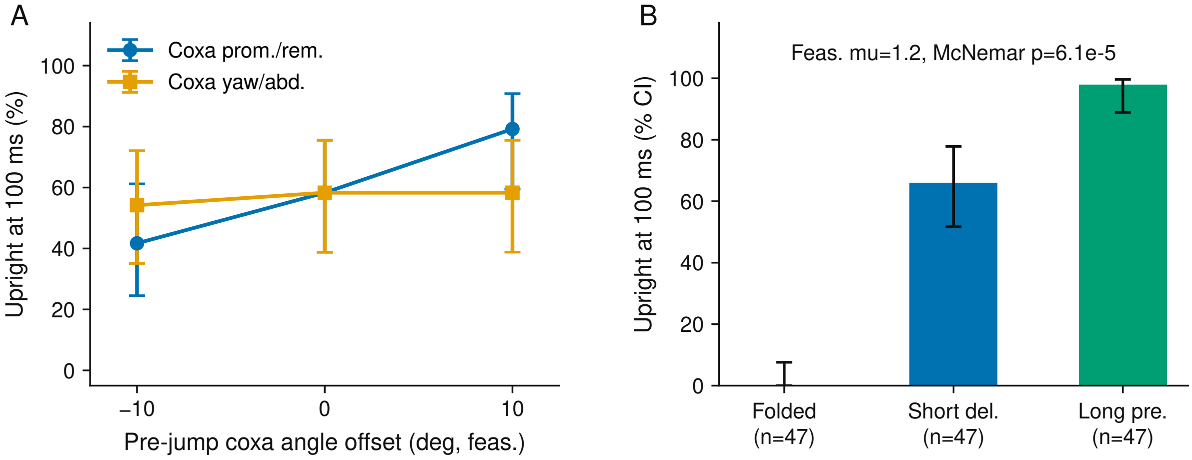



**Figure S3:** Strictly IK-feasible empirical-box replications of pre-jump coxa angle asymmetry and wing deployment timing ($\mu = 1.2$, $c = 0$, 100 ms horizon, Wilson 95% CIs; full data in Table S13). (A) Upright survival across $-10^\circ$, $0^\circ$, and $+10^\circ$ pre-jump coxa promotion/remotion and yaw/abduction offsets at identical footprints (span 2.60 mm, 24/24 feasible per arm). (B) Upright survival on matched strictly IK-feasible stances ($n = 47$ feasible of 48 per mode) comparing folded, short delayed, and long pre-raised wings (exact McNemar short vs long $p = 6.1 \times 10^{-5}$).

#### S3 Three-dimensional Newton–Euler angular momentum accounting and contact-solver audit

World-frame composite angular momentum about the instantaneous whole-body center of mass satisfies the independent Newton–Euler integral

$$\mathbf{L}_{\text{ext}}^{\text{world}}(T_{\text{LO}}) = \mathbf{L}_0^{\text{world}} + \int_0^{T_{\text{LO}}} \left( \sum_k \boldsymbol{\tau}_{\text{contact},k}^{\text{world}} + \boldsymbol{\tau}_{\text{adh}}^{\text{world}} + \boldsymbol{\tau}_{\text{fluid}}^{\text{world}} \right) \mathrm{d}t, \tag{S1}$$

without any fitted or remainder terms. Transforming $\mathbf{L}^{\text{world}}$ into the liftoff thorax body frame via the liftoff rotation matrix $\mathbf{R}(T_{\text{LO}})^\top \mathbf{L}^{\text{world}} = \mathbf{L}^{\text{body}}$ is an algebraic identity verified to $< 10^{-6}\,\text{rad}\,\text{s}^{-1}$ across unit tests. Decomposing the roll-axis world torque into sequential vertical impulse ($T_1$), lateral CoM offset ($T_2$), and lateral ground reaction tipping ($T_3$) leaves a definitional contact-patch remainder $\Delta L_{\text{patch}}$. The sole independent physics test is $\|\mathbf{L}^{\text{world}} - \mathbf{L}_{\text{ext}}^{\text{world}}\|/I_{xx,0}$. Across all 32 contact-solver variants (15 distinct configurations plus one repeated baseline check $\times$ 2 threat sides) on the 100% IK-feasible Card and Dickinson side-escape stance ($x_{\text{mid}} = 0.00$ mm, $\Delta y = 0.13$ mm, span 2.60 mm, crouch 0.30 mm, IK error $= 0.0001$ mm), this independent 3D residual stays $\leq 0.639\,\text{rad}\,\text{s}^{-1}$ (Fig. S4A, Table S8; right threat 15/16 upright vs left threat 8/16 upright, direction 100% away across $11.1^\circ$–$46.9^\circ$; legacy compact-stance solver variants also close $\leq 0.983\,\text{rad}\,\text{s}^{-1}$). Fig. S4B compares maximum floor penetration between strict upstream contact ($245/256 \leq 50\,\mu\text{m}$) and softened contact ($15/128 \leq 50\,\mu\text{m}$) across the compact common-mode-AP stationary-lean ensembles.

#### S4 Electronic Supplementary Material Movies

Three original tracking-camera slow-motion MuJoCo simulations ($1280 \times 720$, 30 fps, H.264, $67\times$ slow motion, 0–50 ms CoM-tracking camera window sampled from full 100 ms physics horizons with calibrated drawn 1 mm pixel scale bars and full realized contact-stance metadata archived in `movie_manifest.json`, each $< 0.6$ MB) accompany this manuscript:

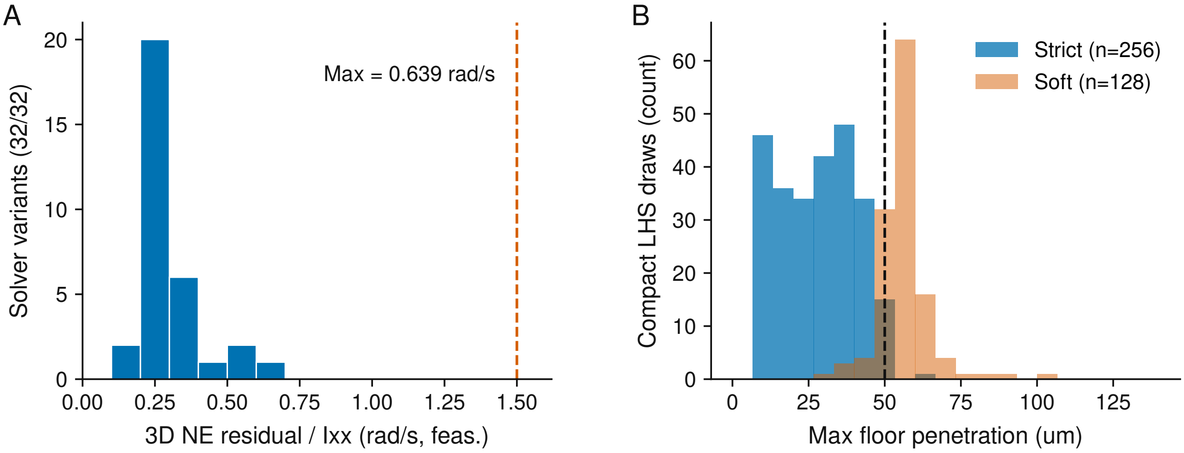


**Figure S4:** Numerical verification and contact-stiffness diagnostics. (A) Independent 3D world-frame Newton–Euler closure residuals across all 32 contact-solver variants on the 100% IK-feasible Card and Dickinson side-escape stance ($x_{\mathrm{mid}} = 0.00\,\mathrm{mm}$, $\Delta y = 0.13\,\mathrm{mm}$, span 2.60 mm, crouch 0.30 mm; all $\leq 0.639\,\mathrm{rad\,s^{-1}}$, below the $1.5\,\mathrm{rad\,s^{-1}}$ acceptance threshold). (B) Maximum floor penetration distributions across the compact stationary-lean uncertainty ensembles under strict upstream contact ($N = 256$) versus softened contact ($N = 128$), with the vertical dashed line marking $50\,\mu\mathrm{m}$.

- **Movie S1 (`Movie_S1_synergy_vs_single_dof_takeoff.mp4`):** Side-by-side rear-view comparison of two-joint middle-leg synergy ($+15.1^\circ$, $0.51\,\mathrm{m\,s^{-1}}$, upright), single-DoF femur drive alone ($+1.3^\circ$, $0.22\,\mathrm{m\,s^{-1}}$, tumbles $146^\circ$), and Cartesian coxa-ray actuation ($-20.8^\circ$ toward threat, pitch tumble $93^\circ$ with dorsal tilt $77^\circ$) from an illustrative 100% IK-feasible stance strictly inside Card and Dickinson's $45^\circ/315^\circ$ forward-lateral box ($x_{\mathrm{mid}} = -0.20\,\mathrm{mm}$, $\Delta y = 0.16\,\mathrm{mm}$, span 2.40 mm, crouch 0.25 mm, IK error $= 0.0016\,\mathrm{mm}$, realized $\gamma_{\mathrm{real}} = 31.3^\circ$, $\mu = 1.2$, $c = 0$).

- **Movie S2 (`Movie_S2_empirical_side_escape_span_reversal.mp4`):** Predicted wide-span steering reversal under identical bilateral two-joint torques on the 100% IK-feasible Card and Dickinson side-escape stance ($x_{\mathrm{mid}} = 0.00\,\mathrm{mm}$, $\Delta y = 0.13\,\mathrm{mm}$, crouch 0.30 mm, right threat, IK error $= 0.0001\,\mathrm{mm}$) contrasting span 2.60 mm ($+38.2^\circ$ upright), span 2.80 mm ($+25.3^\circ$ upright), and span 3.00 mm ($-13.0^\circ$ reversed toward threat, upright on right threat, whereas left threat reverses $-8.3^\circ$ with tilt $96.8^\circ$ on the unmodified skeleton).

- **Movie S3 (`Movie_S3_per_foot_friction_causality.mp4`):** Independent per-foot friction interventions under two-joint synergy on the same 100% IK-feasible Card and Dickinson side-escape stance ($x_{\mathrm{mid}} = 0.00\,\mathrm{mm}$, $\Delta y = 0.13\,\mathrm{mm}$, span 2.60 mm, crouch 0.30 mm, $\gamma_{\mathrm{real}} = 93.5^\circ$–$98.2^\circ$) contrasting intact traction ($\mu = 1.2/1.2$, $+38.2^\circ$ upright), stimulus-foot low friction ($\mu = 1.2/0.2$, $-40.6^\circ$ reversed and tumbling $105^\circ$), and bilateral low friction ($\mu = 0.2/0.2$, $+8.6^\circ$, tumbling $108^\circ$ at this $x_{\mathrm{mid}} = 0$ side-stimulus stance, contrasting with the 69.8% uprightness across the anteriorly offset forward-lateral stances of Main Table 1).

#### S5 Supplementary Tables

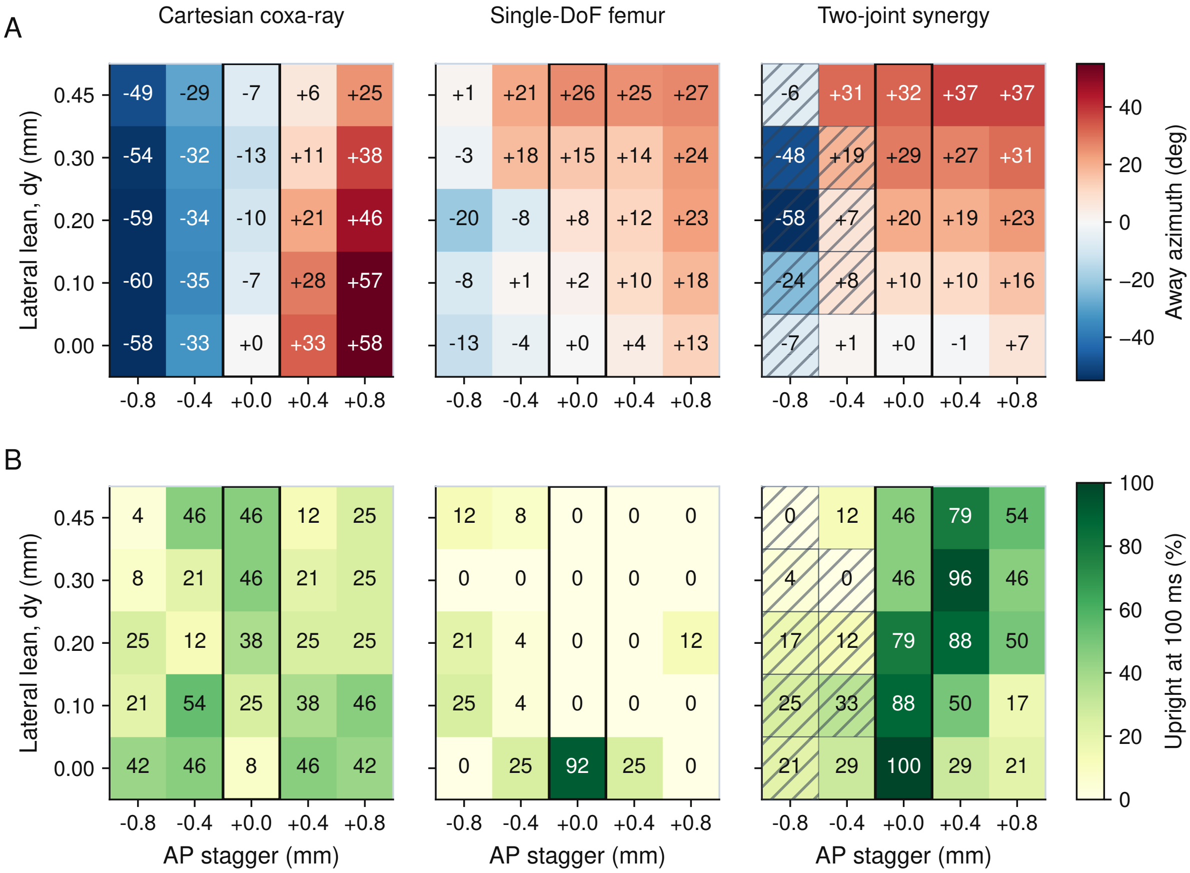


**Figure S5:** Legacy compact-span (1.85 mm) 300-cell × 2-side factorial regime maps comparing Cartesian coxa-ray actuation (left), single-DoF femur actuation (center), and two-joint femur-plus-tibia synergy (right) at $x_{\mathrm{mid}} = -0.43$ mm under strict contact ($c = 0$, 100 ms horizon, short delayed wings, $n = 24$ per tile across four crouches, three $\mu$ values, and both threat sides; 756/1800 overall and 9/72 zero-stagger IK-feasible, see Main Fig. 3 and Table S13 for the 100% strictly IK-feasible 2.40–2.60 mm replication). Black rectangles frame the zero-stagger stationary-T2 lateral-lean column. Diagonal hatching on negative-stagger synergy tiles ($-0.8$ and $-0.4$ mm) marks regions where 61/144 rollouts exceed 50 $\mu$m floor penetration and negative stagger drives toward-threat reversals. (A) Median away launch azimuth (deg). (B) Percentage of rollouts remaining upright over 100 ms (side-separated counts and IK-feasible fractions in Table S2).

**Table S1:** Symmetric no-lean calibration ($\Delta y = 0$, AP stagger = 0, span = 1.85 mm, $x_{\mathrm{mid}} = -0.43$ mm, crouch = 0.30 mm, $\mu = 1.2$, $c = 0$, strict upstream contact; IK error = 0.0001 mm, 100% IK-feasible) against the empirical control short-mode cohort ($n = 155$: push duration 3.67 ms [IQR 3.33–4.00], elevation $50.1^\circ$ [IQR 41.9–57.3]).

| Actuation mode | IK feas. | $\tau_{\mathrm{pk}}$ (dyne cm) | $\rho_{\mathrm{tib}}$ | Push (ms) | Elev. ($^\circ$) | Speed ($\mathrm{m\,s^{-1}}$) | $\lvert\alpha\rvert$ ($^\circ$) | Max pen. ($\mu$m) |
| --- | --- | --- | --- | --- | --- | --- | --- | --- |
| Two-joint synergy (primary) | 1/1 | 1.50 | 0.30 | 3.68 | 56.5 | 0.56 | 0.29 | 11.2 |
| Single-DoF femur (push-matched) | 1/1 | 0.80 | 0.00 | 3.68 | 61.7 | 0.20 | 0.71 | 6.7 |
| Single-DoF femur (speed-matched) | 1/1 | 2.50 | 0.00 | 2.35 | 59.9 | 0.41 | 0.64 | 13.4 |
| Tibia plateau ($\rho_{\mathrm{tib}} = 0.20$) | 1/1 | 1.50 | 0.20 | 3.83 | 56.6 | 0.54 | 0.56 | 11.2 |
| Tibia plateau ($\rho_{\mathrm{tib}} = 0.40$) | 1/1 | 1.50 | 0.40 | 3.60 | 56.3 | 0.57 | 0.19 | 11.3 |
| Tibia plateau ($\rho_{\mathrm{tib}} = 0.50$) | 1/1 | 1.50 | 0.50 | 3.56 | 56.1 | 0.59 | 0.04 | 12.1 |

**Table S2:** Compact-span (1.85 mm) 300-cell × 2-side factorial regime map aggregated by anteroposterior stagger for lateral leans $\Delta y \geq 0.20$ mm ($n = 72$ per row: 36 right and 36 left threats; strict contact, $c = 0$, 100 ms horizon). The IK-feasible column ($\leq 0.03$ mm) flags that compact zero- and negative-stagger rows are predominantly IK-infeasible; see Table S13 for the strictly IK-feasible empirical-box replication.

| Model | AP stag. (mm) | IK feas. | Away ($> 0^\circ$) | Upright (all) | Upright (R / L) | Azimuth med. (IQR) ($^\circ$) | Speed | Pen. $> 50\,\mu$m |
|---|---|---|---|---|---|---|---|---|
| Two-joint synergy | −0.8 | 0/72 | 33.3% [23.5, 44.8] | 6.9% [3.0, 15.2] | 3/36 / 2/36 | −18.7 (−76.4 to +10.3) | 0.22 | 35/72 |
| Two-joint synergy | −0.4 | 0/72 | 84.7% [74.7, 91.2] | 8.3% [3.9, 17.0] | 0/36 / 6/36 | +18.5 (+11.5 to +27.5) | 0.36 | 26/72 |
| Two-joint synergy | +0.0 | 9/72 | 100.0% [94.9, 100.0] | 56.9% [45.4, 67.7] | 14/36 / 27/36 | +28.0 (+21.3 to +33.6) | 0.45 | 0/72 |
| Two-joint synergy | +0.4 | 54/72 | 100.0% [94.9, 100.0] | 87.5% [77.9, 93.3] | 33/36 / 30/36 | +27.2 (+21.4 to +31.6) | 0.50 | 0/72 |
| Two-joint synergy | +0.8 | 72/72 | 100.0% [94.9, 100.0] | 50.0% [38.7, 61.3] | 18/36 / 18/36 | +30.2 (+25.3 to +36.3) | 0.48 | 0/72 |
| Single-DoF femur | −0.8 | 0/72 | 38.9% [28.5, 50.4] | 11.1% [5.7, 20.4] | 2/36 / 6/36 | −7.2 (−24.2 to +10.9) | 0.12 | 16/72 |
| Single-DoF femur | −0.4 | 0/72 | 66.7% [55.2, 76.5] | 4.2% [1.4, 11.5] | 1/36 / 2/36 | +15.4 (−5.7 to +23.1) | 0.16 | 0/72 |
| Single-DoF femur | +0.0 | 9/72 | 94.4% [86.6, 97.8] | 0.0% [0.0, 5.1] | 0/36 / 0/36 | +14.8 (+10.2 to +23.4) | 0.16 | 0/72 |
| Single-DoF femur | +0.4 | 54/72 | 100.0% [94.9, 100.0] | 0.0% [0.0, 5.1] | 0/36 / 0/36 | +17.3 (+13.8 to +24.4) | 0.15 | 0/72 |
| Single-DoF femur | +0.8 | 72/72 | 100.0% [94.9, 100.0] | 4.2% [1.4, 11.5] | 1/36 / 2/36 | +24.9 (+22.6 to +28.7) | 0.16 | 0/72 |
| Cartesian coxa-ray | −0.8 | 0/72 | 11.1% [5.7, 20.4] | 12.5% [6.7, 22.1] | 4/36 / 5/36 | −53.1 (−59.8 to −34.5) | 0.21 | 0/72 |
| Cartesian coxa-ray | −0.4 | 0/72 | 11.1% [5.7, 20.4] | 26.4% [17.6, 37.6] | 9/36 / 10/36 | −29.3 (−35.8 to −17.0) | 0.36 | 0/72 |
| Cartesian coxa-ray | +0.0 | 9/72 | 6.9% [3.0, 15.2] | 43.1% [32.3, 54.6] | 15/36 / 16/36 | −11.0 (−13.6 to −6.7) | 0.39 | 1/72 |
| Cartesian coxa-ray | +0.4 | 54/72 | 91.7% [83.0, 96.1] | 19.4% [12.0, 30.0] | 6/36 / 8/36 | +12.8 (+7.1 to +19.0) | 0.38 | 0/72 |
| Cartesian coxa-ray | +0.8 | 72/72 | 100.0% [94.9, 100.0] | 25.0% [16.4, 36.1] | 9/36 / 9/36 | +36.4 (+28.1 to +44.9) | 0.36 | 0/72 |

**Table S3:** Stance-width bifurcation under two-joint synergy (stationary lean $\Delta y \geq 0.20$ mm, $x_{\text{mid}} = -0.43$ mm, $\mu = 1.2$, $c = 0$, $n = 24$ per span) and compact-span wing-deployment contrast ($n = 24$ per row; see Table S13 for the strictly IK-feasible empirical-box wing replication quoted in the Abstract).

| Condition | $n$ | IK feas. | Away ($> 0^\circ$) | Upright (100 ms) | Azimuth med. (IQR) ($^\circ$) | Speed (m s$^{-1}$) |
|---|---|---|---|---|---|---|
| Span 1.70 mm (short wings) | 24 | 2/24 | 100.0% [86.2, 100.0] | 58.3% [38.8, 75.5] | +28.4 (+22.2 to +36.1) | 0.46 |
| Span 1.85 mm (short wings) | 24 | 3/24 | 100.0% [86.2, 100.0] | 58.3% [38.8, 75.5] | +29.3 (+22.1 to +35.7) | 0.46 |
| Span 2.05 mm (short wings) | 24 | 7/24 | 100.0% [86.2, 100.0] | 45.8% [27.9, 64.9] | +26.2 (+18.8 to +33.4) | 0.46 |
| Span 2.40 mm (short wings) | 24 | 18/24 | 100.0% [86.2, 100.0] | 33.3% [18.0, 53.3] | +15.3 (+12.4 to +21.7) | 0.47 |
| Span 2.80 mm (short wings) | 24 | 24/24 | 70.8% [50.8, 85.1] | 79.2% [59.5, 90.8] | +1.3 (−0.4 to +3.3) | 0.48 |
| Span 3.00 mm (short wings) | 24 | 24/24 | 8.3% [2.3, 25.8] | 100.0% [86.2, 100.0] | −4.9 (−7.6 to −2.5) | 0.47 |
| Span 3.20 mm (short wings) | 24 | 24/24 | 4.2% [0.7, 20.2] | 100.0% [86.2, 100.0] | −9.3 (−11.7 to −7.2) | 0.45 |
| Span 3.36 mm (short wings) | 24 | 24/24 | 8.3% [2.3, 25.8] | 100.0% [86.2, 100.0] | −11.8 (−14.6 to −7.9) | 0.43 |
| Two-joint synergy, short delayed wings (span 1.85) | 24 | 3/24 | 100.0% [86.2, 100.0] | 58.3% [38.8, 75.5] | +29.3 (+22.1 to +35.7) | 0.46 |
| Two-joint synergy, long pre-raised wings (span 1.85) | 24 | 3/24 | 95.8% [79.8, 99.3] | 79.2% [59.5, 90.8] | +28.6 (+22.0 to +35.6) | 0.46 |
| Single-DoF femur, short delayed wings (span 1.85) | 24 | 3/24 | 95.8% [79.8, 99.3] | 0.0% [0.0, 13.8] | +14.9 (+10.8 to +23.4) | 0.16 |
| Single-DoF femur, long pre-raised wings (span 1.85) | 24 | 3/24 | 75.0% [55.1, 88.0] | 33.3% [18.0, 53.3] | +7.9 (+0.9 to +16.9) | 0.17 |
| Compact $\mu = 1.2$ (3 spans), folded wings | 24 | 3/24 | 100.0% [86.2, 100.0] | 8.3% [2.3, 25.8] | +28.5 (+24.6 to +34.0) | 0.45 |
| Compact $\mu = 1.2$ (3 spans), short delayed wings | 24 | 3/24 | 100.0% [86.2, 100.0] | 45.8% [27.9, 64.9] | +28.6 (+24.4 to +34.2) | 0.45 |
| Compact $\mu = 1.2$ (3 spans), long pre-raised wings | 24 | 3/24 | 100.0% [86.2, 100.0] | 70.8% [50.8, 85.1] | +28.3 (+25.1 to +35.0) | 0.45 |

**Table S4:** Pre-jump middle-leg coxa angle asymmetry on the compact 1.85 mm stationary-lean slice (both $-10^\circ$ and $+10^\circ$ signs at fixed footprints under two-joint synergy, $\mu = 1.2$, $c = 0$; see Table S13 for the 100% IK-feasible 2.60 mm replication).

| Coxa joint | Offset ($^\circ$) | IK feas. ($\Delta y \geq 0.20$) | $\Delta y = 0$ az. ($^\circ$) | $\Delta y \geq 0.20$ away | $\Delta y \geq 0.20$ upright | $\Delta y \geq 0.20$ az. ($^\circ$) |
|---|---|---|---|---|---|---|
| Coxa promotion/remotion | −10 | 3/24 | −0.3 | 100.0% [86.2, 100.0] | 29.2% [14.9, 49.2] | +29.0 |
| Coxa promotion/remotion | +0 | 3/24 | +0.0 | 100.0% [86.2, 100.0] | 58.3% [38.8, 75.5] | +29.3 |
| Coxa promotion/remotion | +10 | 4/24 | +0.3 | 100.0% [86.2, 100.0] | 83.3% [64.1, 93.3] | +28.6 |
| Coxa yaw/abduction | −10 | 5/24 | −1.5 | 100.0% [86.2, 100.0] | 12.5% [4.3, 31.0] | +27.2 |
| Coxa yaw/abduction | +0 | 3/24 | +0.0 | 100.0% [86.2, 100.0] | 58.3% [38.8, 75.5] | +29.3 |
| Coxa yaw/abduction | +10 | 3/24 | +1.5 | 100.0% [86.2, 100.0] | 66.7% [46.7, 82.0] | +29.3 |

**Table S5:** Compact-span reference per-foot friction matrix ($x_{\text{mid}} = -0.43$ mm, $\Delta y = 0.30$ mm, span $= 1.85$ mm, $c = 0$; mean of mirrored right and left threat sides; IK error 0.046–0.103 mm, 0/2 IK-feasible). See Main Fig. 4A and Table S13 for the 100% IK-feasible (0.0001 mm) empirical side-escape and forward-lateral friction matrices.

| Crouch | IK feas. | $(\mu_{\text{esc}}, \mu_{\text{stim}})$ | Az. (°) | Elev. (°) | Speed | Upr. (R,L) | Duty E/S | Slip E/S (mm) | Coul. E/S | $\Delta t_{LR}$ (ms) |
|---|---|---|---|---|---|---|---|---|---|---|
| 0.30 mm | 0/2 | (1.2, 1.2) | +31.6 | 54.0 | 0.45 | 2/2 (Y,Y) | 0.76/0.85 | 0.14/0.14 | 0.25/0.18 | +0.42 |
| 0.30 mm | 0/2 | (3.0, 3.0) | +35.8 | 55.3 | 0.45 | 1/2 (N,Y) | 0.85/0.86 | 0.15/0.12 | 0.12/0.10 | +0.21 |
| 0.30 mm | 0/2 | (0.2, 0.2) | +13.9 | 71.9 | 0.26 | 0/2 (N,N) | 0.69/0.72 | 0.60/0.94 | 1.00/1.00 | +0.40 |
| 0.30 mm | 0/2 | (0.2, 1.2) | +36.0 | 56.0 | 0.43 | 1/2 (Y,N) | 0.71/0.89 | 0.70/0.08 | 1.00/0.16 | +0.47 |
| 0.30 mm | 0/2 | (1.2, 0.2) | +7.1 | 55.6 | 0.44 | 1/2 (Y,N) | 0.83/0.80 | 0.11/0.95 | 0.16/1.00 | +0.20 |
| 0.30 mm | 0/2 | (3.0, 1.2) | +36.5 | 55.0 | 0.45 | 1/2 (N,Y) | 0.86/0.86 | 0.15/0.15 | 0.12/0.18 | +0.20 |
| 0.30 mm | 0/2 | (1.2, 3.0) | +30.7 | 54.1 | 0.44 | 2/2 (Y,Y) | 0.77/0.86 | 0.13/0.11 | 0.22/0.13 | +0.45 |
| 0.30 mm | 0/2 | (0.2, 3.0) | +35.5 | 55.4 | 0.43 | 1/2 (Y,N) | 0.72/0.96 | 0.71/0.05 | 1.00/0.04 | +0.41 |
| 0.30 mm | 0/2 | (3.0, 0.2) | +9.2 | 55.1 | 0.43 | 1/2 (Y,N) | 0.86/0.81 | 0.09/0.92 | 0.08/1.00 | +0.22 |
| 0.20 mm | 0/2 | (1.2, 1.2) | +24.3 | 45.8 | 0.43 | 2/2 (Y,Y) | 0.55/0.52 | 0.20/0.21 | 0.32/0.38 | −0.14 |
| 0.20 mm | 0/2 | (3.0, 3.0) | +24.0 | 45.2 | 0.42 | 2/2 (Y,Y) | 0.58/0.52 | 0.17/0.19 | 0.10/0.26 | −0.08 |
| 0.20 mm | 0/2 | (0.2, 0.2) | +7.5 | 76.5 | 0.11 | 0/2 (N,N) | 0.15/0.40 | 0.33/0.80 | 1.00/1.00 | +0.85 |
| 0.20 mm | 0/2 | (0.2, 1.2) | +32.5 | 48.2 | 0.29 | 0/2 (N,N) | 0.17/0.55 | 0.39/0.12 | 1.00/0.44 | +0.96 |
| 0.20 mm | 0/2 | (1.2, 0.2) | +14.3 | 52.3 | 0.24 | 0/2 (N,N) | 0.25/0.41 | 0.12/1.00 | 0.82/1.00 | +0.73 |
| 0.20 mm | 0/2 | (3.0, 1.2) | +25.0 | 45.1 | 0.42 | 2/2 (Y,Y) | 0.58/0.51 | 0.17/0.21 | 0.13/0.34 | −0.09 |
| 0.20 mm | 0/2 | (1.2, 3.0) | +23.5 | 45.9 | 0.43 | 2/2 (Y,Y) | 0.55/0.53 | 0.20/0.18 | 0.30/0.22 | −0.15 |
| 0.20 mm | 0/2 | (0.2, 3.0) | +36.2 | 48.9 | 0.32 | 0/2 (N,N) | 0.14/0.68 | 0.41/0.10 | 1.00/0.07 | +1.50 |
| 0.20 mm | 0/2 | (3.0, 0.2) | +22.0 | 50.6 | 0.29 | 1/2 (N,Y) | 0.59/0.29 | 0.17/0.98 | 0.34/1.00 | −0.83 |

**Table S6:** All 24 deterministic stationary-lean rollouts under two-joint synergy (crouch $= 0.30$ mm, $x_{\text{mid}} = -0.43$ mm, $c = 0$, strict upstream contact, 100 ms horizon; overall 4/24 IK-feasible $\leq 0.03$ mm, specifically the $\Delta y = 0.15$ mm, span $= 2.05$ mm cells).

| Span (mm) | $\Delta y$ (mm) | $\mu$ | Side | IK feas. | Az. (°) | Elev. (°) | Speed | Upright | $L_{\text{body},x}/I_{xx,0}$ |
|---|---|---|---|---|---|---|---|---|---|
| 1.70 | 0.00 | 1.2 | right | No | +0.6 | 53.8 | 0.52 | Yes | −24.3 |
| 1.70 | 0.00 | 1.2 | left | No | −0.6 | 53.8 | 0.52 | Yes | +24.3 |
| 2.00 | 0.00 | 1.2 | right | No | +0.1 | 56.9 | 0.55 | Yes | −45.1 |
| 2.00 | 0.00 | 1.2 | left | No | −0.1 | 56.9 | 0.55 | Yes | +45.1 |
| 2.00 | 0.00 | 0.9 | right | No | +0.5 | 57.6 | 0.56 | Yes | −50.0 |
| 2.00 | 0.00 | 0.9 | left | No | −0.5 | 57.6 | 0.56 | Yes | +50.0 |
| 1.70 | 0.20 | 1.2 | right | No | +24.5 | 54.8 | 0.47 | Yes | +159.2 |
| 1.70 | 0.20 | 1.2 | left | No | +22.4 | 52.7 | 0.47 | No | +197.7 |
| 1.70 | 0.30 | 1.2 | right | No | +33.2 | 54.3 | 0.45 | Yes | +86.8 |
| 1.70 | 0.30 | 1.2 | left | No | +31.9 | 53.0 | 0.45 | Yes | +158.5 |
| 1.70 | 0.35 | 1.2 | right | No | +35.9 | 53.4 | 0.45 | Yes | +67.3 |
| 1.70 | 0.35 | 1.2 | left | No | +35.5 | 52.3 | 0.44 | Yes | +135.5 |
| 2.00 | 0.35 | 1.2 | right | No | +33.5 | 55.4 | 0.43 | Yes | −53.5 |
| 2.00 | 0.35 | 1.2 | left | No | +28.8 | 52.6 | 0.44 | Yes | +60.7 |
| 2.00 | 0.35 | 0.9 | right | No | +26.6 | 55.9 | 0.44 | Yes | −12.4 |
| 2.00 | 0.35 | 0.9 | left | No | +24.7 | 53.1 | 0.45 | Yes | +69.8 |
| 1.70 | 0.40 | 1.2 | right | No | +38.0 | 52.5 | 0.44 | Yes | +54.7 |
| 1.70 | 0.40 | 1.2 | left | No | +35.3 | 50.2 | 0.43 | Yes | +98.1 |
| 1.70 | 0.45 | 1.2 | right | No | +46.6 | 53.6 | 0.46 | Yes | −107.5 |
| 1.70 | 0.45 | 1.2 | left | No | +28.4 | 47.2 | 0.44 | Yes | −160.8 |
| 2.00 | 0.45 | 1.2 | right | No | +43.8 | 59.3 | 0.45 | No | −180.4 |
| 2.00 | 0.45 | 1.2 | left | No | +35.4 | 54.1 | 0.43 | Yes | +31.1 |
| 2.00 | 0.45 | 0.9 | right | No | +29.7 | 56.2 | 0.44 | Yes | −31.6 |
| 2.00 | 0.45 | 0.9 | left | No | +28.3 | 54.6 | 0.43 | Yes | +86.6 |

**Table S7:** Empirical-box uncertainty ensemble ($N = 256$ strict, stances strictly inside Card & Dickinson's $90^\circ/270^\circ$ and $45^\circ/315^\circ$ $\pm 1$ SD boxes, span 1.80–3.40 mm, crouch 0.20–0.30 mm; four gapless IK-feasible span bins summing to $22 + 63 + 64 + 64 = 213/213$) alongside compact posterior reference ensembles ($c = 0$, 100 ms horizon). All Latin hypercube ensembles jointly vary peak torque $\tau_{\text{pk}} \in [1.30, 1.75]$ dyne cm, tibia coupling ratio $\rho_{\text{tib}} \in [0.20, 0.45]$, friction $\mu \in [0.85, 1.60]$, and body mass 0.90–1.10$\times$.

| Ensemble / slice | $N$ | IK feas. | Away ($> 0^\circ$) | Away ($> 10^\circ$) | Upright ($\leq 90^\circ$) | Upr. (R / L) | Gain $\alpha/\gamma$ (95% CI) | Az. med. (IQR) ($^\circ$) |
|---|---|---|---|---|---|---|---|---|
| G3 Empirical box (all 256) | 256 | 213/256 | 66.8% [60.8, 72.3] | 43.0% [37.1, 49.1] | 63.3% [57.2, 68.9] | 82/128 / 80/128 | – | +7.1 (−4.8 to +20.6) |
| G3 Empirical box (IK-feasible) | 213 | 213/213 | 63.4% [56.7, 69.6] | 38.5% [32.2, 45.2] | 68.5% [62.0, 74.4] | 80/114 / 66/99 | – | +5.3 (−5.6 to +19.2) |
| Span $[1.80, 2.20)$ mm | 22 | 22/22 | 100.0% [85.1, 100.0] | 86.4% [66.7, 95.3] | 45.5% [26.9, 65.3] | 3/10 / 7/12 | +0.76 | +24.5 (+15.6 to +33.6) |
| Span $[2.20, 2.60)$ mm | 63 | 63/63 | 100.0% [94.3, 100.0] | 65.1% [52.8, 75.7] | 73.0% [61.0, 82.4] | 22/30 / 24/33 | +0.41 | +15.0 (+8.4 to +25.5) |
| Span $[2.60, 3.00)$ mm | 64 | 64/64 | 75.0% [63.2, 84.0] | 34.4% [23.9, 46.6] | 68.8% [56.6, 78.8] | 23/31 / 21/33 | +0.15 | +4.4 (+0.6 to +11.1) |
| Span $[3.00, 3.40]$ mm | 64 | 64/64 | 3.1% [0.9, 10.7] | 0.0% [0.0, 5.7] | 71.9% [59.9, 81.4] | 32/43 / 14/21 | −0.28 | −10.7 (−21.4 to −5.0) |
| Side $90^\circ/270^\circ$ box (feas.) | 107 | 107/107 | 60.7% [51.3, 69.5] | 49.5% [40.2, 58.9] | 53.3% [43.9, 62.4] | 32/57 / 25/50 | – | +9.6 (−11.9 to +26.6) |
| Fwd-lat $45^\circ/315^\circ$ box (feas.) | 106 | 106/106 | 66.0% [56.6, 74.4] | 27.4% [19.8, 36.5] | 84.0% [75.8, 89.7] | 48/57 / 41/49 | – | +4.1 (−3.9 to +11.6) |
| Compact posterior strict (all) | 256 | 51/256 | 100.0% [98.5, 100.0] | 99.6% [97.8, 99.9] | 52.3% [46.2, 58.4] | – | – | +24.3 (+19.3 to +33.1) |
| Compact posterior strict ($\leq 50\,\mu$m) | 245 | 50/245 | 100.0% [98.5, 100.0] | 99.6% [97.7, 99.9] | 51.8% [45.6, 58.0] | – | – | +24.1 (+19.3 to +33.1) |
| Compact posterior soft (all) | 128 | 21/128 | 100.0% [97.1, 100.0] | 100.0% [97.1, 100.0] | 63.3% [54.7, 71.1] | – | – | +24.2 (+19.3 to +30.1) |
| Cartesian coxa-ray strict (all) | 128 | 25/128 | 6.2% [3.2, 11.8] | 3.1% [1.2, 7.8] | 36.7% [28.9, 45.3] | – | – | −12.6 (−16.4 to −7.3) |

**Table S8:** Complete 32-rollout 100% IK-feasible contact-solver audit on Card & Dickinson's side-escape stance ($x_{\text{mid}} = 0.00$ mm, $\Delta y = 0.13$ mm, span = 2.60 mm, crouch = 0.30 mm, IK error = 0.0001 mm; 16 solver/parameter configurations $\times$ 2 mirrored threat sides; 32/32 IK-feasible). All 32 rollouts launch away ($+11.1^\circ$ on pyramidal impratio = 1 to $+46.9^\circ$ on pyramidal impratio = 10, speed 0.52–0.56 $\text{m s}^{-1}$) and satisfy 3D world-frame Newton–Euler closure ($\leq 0.639\ \text{rad s}^{-1}$). Overall uprightness is 23/32 (right threat 15/16 vs left threat 8/16, where left uprightness depends on cone, impratio, and $\mu$ while direction stays 100% invariant), and liftoff roll rate spans $> 85\ \text{rad s}^{-1}$ across solver variants (legacy compact 1.85 mm 0/32-feasible audit retained in `s8_r3_e3_e6_lhs.json`).

| Solver variant | Side | IK feas. | Az. ($^\circ$) | Speed | Upr. | Pen. ($\mu$m) | NE err. | $L_{\text{world},x}/I_{xx,0}$ | $L_{\text{body},x}/I_{xx,0}$ | Thorax $q_{\text{vel},3}$ |
|---|---|---|---|---|---|---|---|---|---|---|
| sol0005_ell_imp1_ns3 | right | Yes | +28.7 | 0.55 | Yes | 59.6 | 0.258 | −96.3 | −103.2 | −101.7 |
| sol0005_ell_imp1_ns3 | left | Yes | +27.6 | 0.56 | Yes | 60.1 | 0.263 | −104.1 | −88.6 | −73.4 |
| sol0005_pyr_imp1_ns3 | right | Yes | +11.1 | 0.54 | Yes | 71.6 | 0.354 | −130.6 | −126.6 | −152.0 |
| sol0005_pyr_imp1_ns3 | left | Yes | +12.0 | 0.54 | No | 72.2 | 0.315 | −137.7 | −120.5 | −127.5 |
| sol0005_ell_imp10_ns3 | right | Yes | +28.9 | 0.55 | Yes | 51.6 | 0.262 | −98.4 | −105.0 | −106.4 |
| sol0005_ell_imp10_ns3 | left | Yes | +28.0 | 0.55 | Yes | 52.3 | 0.252 | −110.9 | −95.2 | −74.7 |
| sol0005_ell_imp10_ns10 | right | Yes | +28.9 | 0.55 | Yes | 51.6 | 0.262 | −98.4 | −105.0 | −106.4 |
| sol0005_ell_imp10_ns10 | left | Yes | +28.0 | 0.55 | Yes | 52.4 | 0.252 | −110.9 | −95.2 | −74.7 |
| sol0005_ell_imp50_ns10 | right | Yes | +28.3 | 0.55 | Yes | 50.7 | 0.235 | −83.8 | −91.2 | −93.0 |
| sol0005_ell_imp50_ns10 | left | Yes | +28.1 | 0.55 | Yes | 51.6 | 0.294 | −111.6 | −95.0 | −84.8 |
| sol0005_pyr_imp10_ns10 | right | Yes | +25.7 | 0.55 | Yes | 17.1 | 0.224 | −85.9 | −88.8 | −86.3 |
| sol0005_pyr_imp10_ns10 | left | Yes | +24.4 | 0.55 | Yes | 17.4 | 0.260 | −95.0 | −78.6 | −64.6 |
| sol0002_ell_imp1_ns3 | right | Yes | +39.8 | 0.53 | Yes | 20.6 | 0.274 | −86.9 | −95.7 | −92.9 |
| sol0002_ell_imp1_ns3 | left | Yes | +34.7 | 0.54 | No | 20.5 | 0.205 | −90.3 | −71.3 | −37.8 |
| sol0002_pyr_imp1_ns3 | right | Yes | +16.6 | 0.52 | Yes | 29.0 | 0.327 | −122.4 | −123.2 | −144.4 |
| sol0002_pyr_imp1_ns3 | left | Yes | +17.5 | 0.53 | No | 29.1 | 0.321 | −132.1 | −110.8 | −111.2 |
| sol0002_ell_imp10_ns0 | right | Yes | +37.6 | 0.53 | Yes | 10.3 | 0.491 | −88.2 | −96.2 | −99.2 |
| sol0002_ell_imp10_ns0 | left | Yes | +33.6 | 0.54 | No | 10.6 | 0.211 | −107.6 | −87.8 | −59.6 |
| sol0002_ell_imp10_ns3 | right | Yes | +38.2 | 0.53 | Yes | 11.2 | 0.501 | −90.0 | −97.9 | −97.7 |
| sol0002_ell_imp10_ns3 | left | Yes | +33.7 | 0.54 | Yes | 11.1 | 0.205 | −97.4 | −78.9 | −47.4 |
| sol0002_ell_imp10_ns10 | right | Yes | +38.2 | 0.53 | Yes | 11.2 | 0.502 | −90.0 | −97.8 | −97.7 |
| sol0002_ell_imp10_ns10 | left | Yes | +33.7 | 0.54 | Yes | 11.1 | 0.205 | −97.4 | −78.9 | −47.4 |
| sol0002_ell_imp50_ns10 | right | Yes | +37.7 | 0.53 | Yes | 10.4 | 0.181 | −84.3 | −92.1 | −90.8 |
| sol0002_ell_imp50_ns10 | left | Yes | +33.9 | 0.54 | No | 10.7 | 0.206 | −106.8 | −86.9 | −59.3 |
| sol0002_pyr_imp10_ns10 | right | Yes | +46.9 | 0.53 | Yes | 0.3 | 0.189 | −87.2 | −88.0 | −84.9 |
| sol0002_pyr_imp10_ns10 | left | Yes | +40.3 | 0.54 | No | 0.2 | 0.272 | −96.2 | −70.8 | −49.3 |
| sol0002_ell_imp10_ns10_mu09 | right | Yes | +29.7 | 0.53 | Yes | 11.4 | 0.258 | −110.4 | −120.0 | −143.1 |
| sol0002_ell_imp10_ns10_mu09 | left | Yes | +28.1 | 0.54 | No | 11.5 | 0.263 | −122.4 | −110.0 | −110.7 |
| sol0002_ell_imp10_ns10_mu15 | right | Yes | +34.7 | 0.53 | Yes | 11.2 | 0.363 | −91.8 | −99.3 | −94.6 |
| sol0002_ell_imp10_ns10_mu15 | left | Yes | +31.7 | 0.53 | Yes | 11.2 | 0.287 | −98.8 | −79.5 | −53.5 |
| sol0002_ell_imp10_ns10_c020 | right | Yes | +41.9 | 0.52 | No | 11.2 | 0.639 | −175.7 | −174.9 | −260.9 |
| sol0002_ell_imp10_ns10_c020 | left | Yes | +37.9 | 0.52 | No | 11.1 | 0.360 | −189.2 | −162.9 | −220.3 |

**Table S9:** Digitized pre-jump ($t_{\text{pre}}$) center-of-mass cluster means ($\pm 1$ SD) relative to the middle-leg tarsal midpoint from Card & Dickinson (2008b, Fig. 2B, sector color key per their Fig. 2B legend) [3], converted from the head-to-abdomen midpoint frame to the unmodified `flybody` true 3D CoM frame ($x_{\text{mid,true}} = -x_{\text{CD}} - 0.0106$ mm on body length 3.10 mm; empirical data, IK not applicable). Axis-collinear cluster SDs ($270^\circ$ right and $180^\circ$ backward) are verified directly against same-hue scatter points.

| Jump-angle sector | IK feas. | $x_{\text{CD}} \pm$ SD (mm) | $y_{\text{CD}} \pm$ SD (mm) | $x_{\text{mid,true}}$ (mm) | $\lvert\Delta y\rvert$ (mm) | $\gamma_{\text{fwd}}$ ($^\circ$) |
| --- | --- | --- | --- | --- | --- | --- |
| 0 forward red | n/a (emp.) | $+0.325 \pm 0.143$ | $-0.019 \pm 0.086$ | $-0.336$ | 0.019 | 3.4 |
| 45 fwd left yellow | n/a (emp.) | $+0.226 \pm 0.147$ | $+0.112 \pm 0.112$ | $-0.236$ | 0.112 | 26.4 |
| 90 left yellowgreen | n/a (emp.) | $-0.007 \pm 0.163$ | $+0.128 \pm 0.067$ | $-0.004$ | 0.128 | 93.1 |
| 135 rear left green | n/a (emp.) | $-0.272 \pm 0.122$ | $+0.112 \pm 0.088$ | $+0.262$ | 0.112 | 157.7 |
| 180 backward cyan | n/a (emp.) | $-0.510 \pm 0.079$ | $-0.008 \pm 0.051$ | $+0.500$ | 0.008 | 179.1 |
| 225 rear right blue | n/a (emp.) | $-0.398 \pm 0.253$ | $-0.083 \pm 0.086$ | $+0.388$ | 0.083 | 168.3 |
| 270 right purple | n/a (emp.) | $-0.003 \pm 0.163$ | $-0.129 \pm 0.100$ | $-0.007$ | 0.129 | 91.4 |
| 315 fwd right magenta | n/a (emp.) | $+0.188 \pm 0.212$ | $-0.105 \pm 0.086$ | $-0.199$ | 0.105 | 29.1 |

**Table S10:** Compact-span (1.85 mm, $x_{\text{mid}} = -0.43$ mm) physiological sensitivity checks under two-joint synergy (strict contact, $c = 0$, 100 ms horizon; 0% IK-feasible at this compact span; see Table S13 for the 100% IK-feasible 2.60 mm tibia-delay replication): (a) tibia extensor onset delay ($0.0, 0.5, 0.7$ ms; $n = 12$ each), (b) extended tibia coupling $\rho_{\text{tib}} \in [0.10, 0.50]$ ($n = 6$ each at crouch 0.30 mm), and (c) grounded versus retracted forelegs and hindlegs (T1/T3) under two-joint synergy ($n = 8$ each).

| Sensitivity arm | $n$ | IK feas. | Away ($> 0^\circ$) | Upright ($\leq 90^\circ$) | Azimuth med. (IQR) ($^\circ$) | Speed ($\text{m s}^{-1}$) |
| --- | --- | --- | --- | --- | --- | --- |
| Tibia onset delay 0.0 ms | 12 | 0/12 | 100.0% [75.8, 100.0] | 91.7% [64.6, 98.5] | +24.3 (+18.7 to +31.6) | 0.45 |
| Tibia onset delay 0.5 ms | 12 | 0/12 | 100.0% [75.8, 100.0] | 66.7% [39.1, 86.2] | +24.1 (+21.4 to +35.9) | 0.45 |
| Tibia onset delay 0.7 ms | 12 | 0/12 | 100.0% [75.8, 100.0] | 66.7% [39.1, 86.2] | +30.6 (+22.4 to +36.5) | 0.44 |
| Tibia coupling $\rho_{\text{tib}} = 0.10$ (cr. 0.30) | 6 | 0/6 | 100.0% [61.0, 100.0] | 100.0% [61.0, 100.0] | +33.8 (+24.9 to +41.1) | 0.43 |
| Tibia coupling $\rho_{\text{tib}} = 0.15$ (cr. 0.30) | 6 | 0/6 | 100.0% [61.0, 100.0] | 100.0% [61.0, 100.0] | +33.1 (+24.8 to +39.4) | 0.43 |
| Tibia coupling $\rho_{\text{tib}} = 0.20$ (cr. 0.30) | 6 | 0/6 | 100.0% [61.0, 100.0] | 100.0% [61.0, 100.0] | +32.4 (+24.3 to +38.0) | 0.44 |
| Tibia coupling $\rho_{\text{tib}} = 0.30$ (cr. 0.30) | 6 | 0/6 | 100.0% [61.0, 100.0] | 100.0% [61.0, 100.0] | +31.6 (+23.8 to +36.4) | 0.46 |
| Tibia coupling $\rho_{\text{tib}} = 0.40$ (cr. 0.30) | 6 | 0/6 | 100.0% [61.0, 100.0] | 100.0% [61.0, 100.0] | +33.4 (+23.0 to +40.9) | 0.49 |
| Tibia coupling $\rho_{\text{tib}} = 0.50$ (cr. 0.30) | 6 | 0/6 | 100.0% [61.0, 100.0] | 100.0% [61.0, 100.0] | +31.9 (+22.4 to +36.7) | 0.51 |
| T1/T3 retracted (baseline synergy) | 8 | 0/8 | 100.0% [67.6, 100.0] | 100.0% [67.6, 100.0] | +22.6 (+18.7 to +26.3) | 0.46 |
| T1/T3 grounded (under synergy) | 8 | 0/8 | 100.0% [67.6, 100.0] | 100.0% [67.6, 100.0] | +24.5 (+20.6 to +29.7) | 0.45 |

**Table S11:** Inverse-kinematics reachability sensitivity comparing level-thorax stance IK ($0^\circ$ roll/pitch) versus free thorax roll and pitch ($\pm 15^\circ$) on Card & Dickinson's side-escape stance ($x_{\text{mid}} = 0.00$ mm, $\Delta y = 0.13$ mm, crouch = 0.25 mm, right threat, $\mu = 1.2$, $c = 0$). Across the full 480-point stance grid, freeing thorax roll/pitch increases feasibility from 371/480 (77.3%) to 396/480 (82.5%); narrow span (1.85 mm) at $x_{\text{mid}} = 0$ remains geometrically infeasible under both priors, whereas spans 2.40–3.00 mm at $\Delta y = 0.13$ mm achieve IK error $\leq 0.022$ mm.

| IK thorax prior | Span (mm) | IK err. (mm) | IK feas. | Realized $\gamma$ ($^\circ$) | Pre-jump roll ($^\circ$) | Away az. ($^\circ$) | Upright |
| --- | --- | --- | --- | --- | --- | --- | --- |
| Level ($0^\circ$) | 1.85 | 0.1172 | No | $-43.6$ | $-15.5$ | $-10.7$ | No |
| Level ($0^\circ$) | 2.20 | 0.0052 | Yes | $+66.0$ | $-0.1$ | $+41.9$ | No |
| Level ($0^\circ$) | 2.60 | 0.0001 | Yes | $+70.0$ | $-0.1$ | $+21.1$ | Yes |
| Level ($0^\circ$) | 3.00 | 0.0001 | Yes | $+75.6$ | $-0.1$ | $-1.6$ | Yes |
| Free ($\pm 15^\circ$) | 1.85 | 0.0962 | No | $-146.0$ | $-9.1$ | $+41.4$ | No |
| Free ($\pm 15^\circ$) | 2.20 | 0.0022 | Yes | $+83.7$ | $+13.3$ | $+51.5$ | No |
| Free ($\pm 15^\circ$) | 2.60 | 0.0001 | Yes | $+81.4$ | $-4.7$ | $+28.2$ | Yes |
| Free ($\pm 15^\circ$) | 3.00 | 0.0001 | Yes | $+77.4$ | $-10.9$ | $-17.7$ | Yes |

**Table S12:** Symmetrized-model control mirroring the left T2 kinematic chain onto the right (`data/fruitfly_t2_symmetrized.xml`, rest claw mirror mismatch reduced from $65\,\mu$m to $0.33\,\mu$m) versus unmodified `fruitfly.xml` on (top) the 72-rollout compact stationary-lean slice (9/72 IK-feasible) and (bottom) Card & Dickinson's side-escape stance ($x_{\text{mid}} = 0.00$ mm, $\Delta y = 0.13$ mm, crouch = 0.30 mm, strict contact, $c = 0$; 2.20 mm is borderline infeasible at 0.030–0.034 mm and tumbles, while 2.40–3.20 mm are 100% IK-feasible). On the symmetrized model, right/left azimuth gaps stay $< 0.5^\circ$ across 2.40–2.80 mm ($1.05^\circ$ at 2.20 mm, $1.12^\circ$ at 3.00 mm, $3.85^\circ$ at 3.20 mm).

| Model / condition | Side | IK err. (mm) | IK feas. | Realized $\gamma$ ($^\circ$) | Away az. ($^\circ$) | $L_{\text{body},x}/I_{xx,0}$ | Upright |
|---|---|---|---|---|---|---|---|
| E2 stationary ($n = 72$), unmodified | R / L | – | 9/72 | – | +28.0 | med. gap +30 (F2) | 14/36 / 27/36 (56.9%) |
| E2 stationary ($n = 72$), symmetrized T2 | R / L | – | 9/72 | – | +27.2 | parity restored | 24/36 / 25/36 (68.1%) |
| Side escape, span 2.20 mm (Unmodified) | right | 0.0335 | No | +70.2 | +42.8 | +194.3 | No |
| Side escape, span 2.20 mm (Unmodified) | left | 0.0302 | No | +70.4 | +43.4 | +191.9 | No |
| Side escape, span 2.40 mm (Unmodified) | right | 0.0137 | Yes | +89.4 | +48.1 | +16.6 | Yes |
| Side escape, span 2.40 mm (Unmodified) | left | 0.0216 | Yes | +88.9 | +43.5 | +14.3 | Yes |
| Side escape, span 2.60 mm (Unmodified) | right | 0.0001 | Yes | +93.5 | +38.2 | −97.8 | Yes |
| Side escape, span 2.60 mm (Unmodified) | left | 0.0001 | Yes | +91.1 | +33.7 | −78.9 | Yes |
| Side escape, span 2.80 mm (Unmodified) | right | 0.0001 | Yes | +94.6 | +25.3 | −135.1 | Yes |
| Side escape, span 2.80 mm (Unmodified) | left | 0.0001 | Yes | +94.4 | +22.8 | −115.7 | No |
| Side escape, span 3.00 mm (Unmodified) | right | 0.0001 | Yes | +97.4 | −13.0 | −72.8 | Yes |
| Side escape, span 3.00 mm (Unmodified) | left | 0.0001 | Yes | +97.3 | −8.3 | −62.6 | No |
| Side escape, span 3.20 mm (Unmodified) | right | 0.0001 | Yes | +98.5 | −38.8 | −34.3 | No |
| Side escape, span 3.20 mm (Unmodified) | left | 0.0001 | Yes | +99.9 | −37.9 | −37.8 | No |
| Side escape, span 2.20 mm (Symmetrized T2) | right | 0.0314 | No | +70.1 | +43.9 | +203.0 | No |
| Side escape, span 2.20 mm (Symmetrized T2) | left | 0.0329 | No | +69.6 | +44.9 | +202.1 | No |
| Side escape, span 2.40 mm (Symmetrized T2) | right | 0.0140 | Yes | +89.2 | +49.3 | +37.2 | Yes |
| Side escape, span 2.40 mm (Symmetrized T2) | left | 0.0138 | Yes | +89.5 | +49.7 | +36.1 | Yes |
| Side escape, span 2.60 mm (Symmetrized T2) | right | 0.0001 | Yes | +90.4 | +39.1 | −82.4 | Yes |
| Side escape, span 2.60 mm (Symmetrized T2) | left | 0.0001 | Yes | +91.2 | +39.4 | −84.5 | Yes |
| Side escape, span 2.80 mm (Symmetrized T2) | right | 0.0001 | Yes | +97.3 | +27.4 | −120.6 | Yes |
| Side escape, span 2.80 mm (Symmetrized T2) | left | 0.0001 | Yes | +98.1 | +27.1 | −114.2 | Yes |
| Side escape, span 3.00 mm (Symmetrized T2) | right | 0.0001 | Yes | +96.8 | −8.7 | −81.4 | Yes |
| Side escape, span 3.00 mm (Symmetrized T2) | left | 0.0001 | Yes | +97.7 | −9.9 | −62.5 | Yes |
| Side escape, span 3.20 mm (Symmetrized T2) | right | 0.0001 | Yes | +98.9 | −42.5 | −31.5 | No |
| Side escape, span 3.20 mm (Symmetrized T2) | left | 0.0001 | Yes | +98.9 | −38.6 | −62.2 | No |

**Table S13:** Strictly IK-feasible ($\leq 0.03$ mm) empirical-box replications of all five core mechanical controls ($N = 648$ rollouts total, strict contact, $c = 0$, 100 ms horizon): (a) three-way actuation comparison ($x_{\text{mid}} \in \{-0.30, -0.15, 0.00\}$, $\Delta y \in \{0.10, 0.15, 0.20\}$, span $\{2.40, 2.60\}$, crouch $\{0.20, 0.30\}$ mm; 71/72 feasible, strictly feasible subset reported), (b) matched wing-mode contrast quoted in the Abstract (47/48 feasible, McNemar short vs long $p = 6.1 \times 10^{-5}$), (c) per-foot friction causality on the 100% IK-feasible side-escape (0.0001 mm) and forward-lateral (0.0016 mm) cells, (d) tibia onset delay (24/24 feasible at span 2.60 mm), and (e) pre-jump coxa angle asymmetry (24/24 feasible at span 2.60 mm).

| Feasible control arm | $n$ | IK feas. | Away ($> 0^\circ$) | Away ($> 10^\circ$) | Upright ($\leq 90^\circ$) | Azimuth med. (IQR) ($^\circ$) | Speed ($\text{m s}^{-1}$) |
|---|---|---|---|---|---|---|---|
| 3-way: Two-joint synergy | 71 | 71/71 | 100.0% [94.9, 100.0] | 74.6% [63.4, 83.3] | 76.1% [65.0, 84.5] | +15.7 (+10.5 to +23.1) | 0.51 |
| 3-way: Single-DoF femur | 71 | 71/71 | 95.8% [88.3, 98.6] | 18.3% [11.0, 28.8] | 67.6% [56.1, 77.3] | +3.8 (+2.0 to +6.3) | 0.23 |
| 3-way: Cartesian coxa-ray | 71 | 71/71 | 0.0% [0.0, 5.1] | 0.0% [0.0, 5.1] | 66.2% [54.6, 76.1] | −31.6 (−49.1 to −17.5) | 0.38 |
| Wings: Folded | 47 | 47/47 | 100.0% [92.4, 100.0] | 85.1% [72.3, 92.6] | 0.0% [0.0, 7.6] | +17.3 (+12.8 to +23.7) | 0.50 |
| Wings: Short delayed | 47 | 47/47 | 100.0% [92.4, 100.0] | 85.1% [72.3, 92.6] | 66.0% [51.7, 77.8] | +17.6 (+13.0 to +24.1) | 0.50 |
| Wings: Long pre-raised | 47 | 47/47 | 100.0% [92.4, 100.0] | 89.4% [77.4, 95.4] | 97.9% [88.9, 99.6] | +17.0 (+12.8 to +23.1) | 0.50 |
| Friction Side cell (cr. 0.30), $\mu = 1.2/1.2$ | 2 | 2/2 | 2/2 | 2/2 | 2/2 | +35.9 | 0.53 |
| Friction Side cell (cr. 0.30), $\mu = 0.2/1.2$ | 2 | 2/2 | 2/2 | 2/2 | 2/2 | +49.3 | 0.48 |
| Friction Side cell (cr. 0.30), $\mu = 1.2/0.2$ | 2 | 2/2 | 0/2 | 0/2 | 0/2 | −38.9 | 0.53 |
| Friction Side cell (cr. 0.30), $\mu = 0.2/0.2$ | 2 | 2/2 | 2/2 | 0/2 | 0/2 | +8.6 | 0.51 |
| Friction Side cell (cr. 0.20), $\mu = 1.2/1.2$ | 2 | 2/2 | 2/2 | 2/2 | 2/2 | +16.1 | 0.50 |
| Friction Side cell (cr. 0.20), $\mu = 0.2/1.2$ | 2 | 2/2 | 2/2 | 2/2 | 2/2 | +42.2 | 0.40 |
| Friction Side cell (cr. 0.20), $\mu = 1.2/0.2$ | 2 | 2/2 | 0/2 | 0/2 | 0/2 | −23.7 | 0.48 |
| Friction Side cell (cr. 0.20), $\mu = 0.2/0.2$ | 2 | 2/2 | 2/2 | 2/2 | 2/2 | +16.5 | 0.41 |
| Friction Fwd-lat cell (cr. 0.30), $\mu = 1.2/1.2$ | 2 | 2/2 | 2/2 | 2/2 | 2/2 | +19.3 | 0.53 |
| Friction Fwd-lat cell (cr. 0.30), $\mu = 0.2/1.2$ | 2 | 2/2 | 2/2 | 2/2 | 2/2 | +45.2 | 0.42 |
| Friction Fwd-lat cell (cr. 0.30), $\mu = 1.2/0.2$ | 2 | 2/2 | 0/2 | 0/2 | 2/2 | −11.3 | 0.52 |
| Friction Fwd-lat cell (cr. 0.30), $\mu = 0.2/0.2$ | 2 | 2/2 | 2/2 | 2/2 | 2/2 | +17.2 | 0.49 |
| Tibia delay 0.0 ms (span 2.60) | 24 | 24/24 | 100.0% [86.2, 100.0] | 75.0% [55.1, 88.0] | 58.3% [38.8, 75.5] | +16.1 (+10.8 to +22.3) | 0.50 |
| Tibia delay 0.5 ms (span 2.60) | 24 | 24/24 | 100.0% [86.2, 100.0] | 87.5% [69.0, 95.7] | 66.7% [46.7, 82.0] | +16.1 (+11.5 to +22.1) | 0.50 |
| Tibia delay 0.7 ms (span 2.60) | 24 | 24/24 | 100.0% [86.2, 100.0] | 87.5% [69.0, 95.7] | 70.8% [50.8, 85.1] | +15.7 (+11.1 to +21.8) | 0.50 |
| Coxa prom./rem. $-10^\circ$ (span 2.60) | 24 | 24/24 | 100.0% [86.2, 100.0] | 83.3% [64.1, 93.3] | 41.7% [24.5, 61.2] | +16.5 (+10.5 to +22.2) | 0.50 |
| Coxa prom./rem. $0^\circ$ (span 2.60) | 24 | 24/24 | 100.0% [86.2, 100.0] | 75.0% [55.1, 88.0] | 58.3% [38.8, 75.5] | +16.1 (+10.8 to +22.3) | 0.50 |
| Coxa prom./rem. $+10^\circ$ (span 2.60) | 24 | 24/24 | 100.0% [86.2, 100.0] | 83.3% [64.1, 93.3] | 79.2% [59.5, 90.8] | +15.9 (+11.3 to +22.0) | 0.50 |

**Table S14:** Active bilateral asymmetry dose-response across 17 arms on strictly IK-feasible side-box stances ($N = 23$ feasible of 24 stances at $x_{\mathrm{mid}} \in \{-0.12, 0.00\}$, $\Delta y \in \{0.10, 0.15, 0.20\}$, span $\{2.40, 2.60\}$, crouch 0.25 mm; 408 rollouts plus 23 wing-schedule shift controls). Empirical Card & Dickinson Fig. 2C benchmark ($n = 75$ circularly unwrapped): median $\alpha/\gamma = 0.795$ [0.678, 0.851], OLS-with-intercept $k = 0.70$ [0.52, 0.89], $b = +4.6^\circ$ [-16.6, +25.4]. Shifting the wing schedule $+0.8$ ms later on the $-0.8$ ms lead arm changes launch azimuth by median $-0.50^\circ$ (max $|\Delta\alpha| = 0.82^\circ$), confirming that the away shift arises from bilateral leg timing rather than earlier relative wing deployment. See Table S15 for full 213-draw propagation separating slope $k$ from additive offset $b$.

| Active dose-response arm | IK feas. | Median $\alpha/\gamma$ (95% CI) | Origin slope (95% CI) | Med. $\alpha$ ($^\circ$) | Paired $\Delta\alpha$ (Wilcoxon $p$) | Upright ($\leq 90^\circ$) | Speed ($\mathrm{m\,s^{-1}}$) |
|---|---|---|---|---|---|---|---|
| Symmetric baseline (passive) | 23/23 | 0.364 [0.333, 0.425] | 0.392 [0.349, 0.439] | +18.9 | ref. | 22/23 (95.7%) | 0.51 |
| Stim. TTM lag +0.2 ms | 23/23 | 0.290 [0.240, 0.366] | 0.315 [0.265, 0.367] | +15.1 | $-4.2$ ($2.7 \times 10^{-5}$) | 23/23 (100.0%) | 0.49 |
| Stim. TTM lag +0.4 ms | 23/23 | 0.178 [0.134, 0.262] | 0.212 [0.153, 0.273] | +9.8 | $-9.4$ ($2.7 \times 10^{-5}$) | 23/23 (100.0%) | 0.47 |
| Stim. TTM lag +0.6 ms | 23/23 | 0.017 [-0.013, 0.144] | 0.068 [-0.000, 0.142] | +0.6 | $-16.5$ ($2.7 \times 10^{-5}$) | 23/23 (100.0%) | 0.45 |
| Stim. TTM lead −0.2 ms | 23/23 | 0.438 [0.418, 0.510] | 0.468 [0.428, 0.511] | +22.9 | $+4.5$ ($2.7 \times 10^{-5}$) | 21/23 (91.3%) | 0.52 |
| Stim. TTM lead −0.4 ms | 23/23 | 0.528 [0.500, 0.589] | 0.543 [0.506, 0.585] | +28.7 | $+9.5$ ($2.7 \times 10^{-5}$) | 23/23 (100.0%) | 0.53 |
| Stim. TTM lead −0.6 ms | 23/23 | 0.621 [0.560, 0.694] | 0.622 [0.585, 0.664] | +35.1 | $+13.6$ ($2.7 \times 10^{-5}$) | 23/23 (100.0%) | 0.52 |
| Stim. TTM lead −0.8 ms | 23/23 | 0.685 [0.608, 0.790] | 0.684 [0.642, 0.731] | +39.0 | $+16.7$ ($2.7 \times 10^{-5}$) | 23/23 (100.0%) | 0.52 |
| Stim. TTM lead −1.0 ms | 23/23 | 0.742 [0.666, 0.859] | 0.737 [0.694, 0.787] | +42.7 | $+19.8$ ($2.7 \times 10^{-5}$) | 18/23 (78.3%) | 0.51 |
| Stim. torque +10% | 23/23 | 0.460 [0.448, 0.539] | 0.479 [0.444, 0.518] | +24.3 | $+4.9$ ($2.7 \times 10^{-5}$) | 23/23 (100.0%) | 0.53 |
| Stim. torque +20% | 23/23 | 0.542 [0.530, 0.618] | 0.553 [0.523, 0.587] | +30.7 | $+9.2$ ($2.7 \times 10^{-5}$) | 21/23 (91.3%) | 0.55 |
| Stim. torque −10% | 23/23 | 0.258 [0.204, 0.327] | 0.280 [0.225, 0.336] | +13.5 | $-5.9$ ($2.7 \times 10^{-5}$) | 20/23 (87.0%) | 0.49 |
| Stim. torque −20% | 23/23 | 0.058 [0.045, 0.182] | 0.131 [0.063, 0.201] | +3.9 | $-13.4$ ($2.7 \times 10^{-5}$) | 18/23 (78.3%) | 0.46 |
| Combo: lead −0.4 ms + +15% | 23/23 | 0.672 [0.610, 0.753] | 0.667 [0.634, 0.705] | +38.9 | $+15.9$ ($2.7 \times 10^{-5}$) | 22/23 (95.7%) | 0.54 |
| Coxa prom./rem. $-10^\circ$ | 23/23 | 0.367 [0.336, 0.449] | 0.398 [0.355, 0.445] | +18.9 | $+0.5$ (0.014) | 20/23 (87.0%) | 0.51 |
| Coxa prom./rem. $+10^\circ$ | 23/23 | 0.365 [0.323, 0.411] | 0.378 [0.334, 0.423] | +18.7 | $-0.6$ ($9.9 \times 10^{-5}$) | 23/23 (100.0%) | 0.51 |
| Coxa prom./rem. $+15^\circ$ | 23/23 | 0.368 [0.315, 0.403] | 0.369 [0.324, 0.415] | +18.2 | $-0.9$ ($6.0 \times 10^{-5}$) | 23/23 (100.0%) | 0.52 |
| Control: lead −0.8 ms, wing +0.8 ms | 23/23 | 0.675 [0.601, 0.784] | 0.677 [0.634, 0.722] | +38.4 | $-0.50$ vs unsh. | 20/23 (87.0%) | 0.54 |

**Table S15:** Full 213-draw IK-feasible empirical-box propagation of six bilateral drive arms across all four gapless span bins (all six arms run from identical 4-decimal empirical-box inputs so pairs match draw-for-draw: 213 paired synchronous rollouts plus 1,065 active rollouts; 100% IK-feasible $\leq 0.03$ mm; input-rounding sensitivity versus full-precision LHS is negligible on upright rollouts, median $0.07^\circ$, and concentrated in tumbling rollouts). Ordinary-least-squares fits with intercept ($\alpha = k\gamma_{\mathrm{real}} + b$, 10,000-resample bootstrap 95% CIs) separate slope $k$ from additive away bias $b$. Stimulus-side TTM lead ($-0.6$ to $-0.8$ ms) or torque asymmetry adds an $+6$ to $+9^\circ$ away offset with a modest slope increase ($k : 0.44 \rightarrow 0.54$), raising median $\alpha/\gamma$ at 2.20–2.60 mm unevenly across forward-lateral vs side boxes, overshooting at narrow spans (1.80–2.20 mm), and abolishing the wide-span ($\geq 3.00$ mm) reversal while lowering side-box uprightness. Full per-box breakdown is archived in `audit/r7_b1_span_box_table.csv` and `audit/r8_b1_paired_sync_213.csv`.

| Arm | Span bin (mm) | $n$ | IK feas. | Away ($> 0^\circ$) | Upright ($\leq 90^\circ$) | Med. $\alpha/\gamma$ (95% CI) | Fl / Side $\alpha/\gamma$ | OLS slope $k$ (95% CI) | OLS intercept $b$ ($^\circ$, 95% CI) | Side upr. |
|---|---|---|---|---|---|---|---|---|---|---|
| Card & Dickinson Fig. 2C | empirical | 75 | n/a | 90.7% | – | 0.795 [0.68, 0.85] | – | 0.70 [0.52, 0.89] | +4.6 [-16.6, +25.4] | – |
| Synchronous (paired) | 1.80-2.20 | 22 | 22/22 | 100.0% | 45.5% (27–65) | +0.76 [+0.61, +0.95] | +0.79 / +0.56 | +0.34 [+0.28, +0.58] | +12.3 [+5.8, +16.2] | 14% |
| | 2.20-2.60 | 63 | 63/63 | 100.0% | 73.0% (61–82) | +0.41 [+0.39, +0.47] | +0.41 / +0.41 | +0.44 [+0.30, +0.55] | −0.2 [-4.0, +4.2] | 67% |
| | 2.60-3.00 | 64 | 64/64 | 75.0% | 68.8% (57–79) | +0.15 [+0.11, +0.18] | +0.14 / +0.15 | +0.23 [-0.02, +0.50] | −4.2 [-14.2, +5.4] | 52% |
| | 3.00-3.40 | 64 | 64/64 | 4.7% | 71.9% (60–81) | −0.28 [-0.32, -0.23] | -0.30 / -0.27 | −0.32 [-0.44, -0.20] | +1.4 [-3.4, +6.0] | 51% |
| Lead −0.4 ms | 1.80-2.20 | 22 | 22/22 | 100.0% | 40.9% (23–61) | +0.97 [+0.77, +1.21] | +1.04 / +0.74 | +0.42 [+0.36, +0.69] | +16.9 [+9.4, +22.2] | 14% |
| | 2.20-2.60 | 63 | 63/63 | 100.0% | 74.6% (63–84) | +0.63 [+0.56, +0.69] | +0.67 / +0.61 | +0.51 [+0.39, +0.60] | +3.5 [+0.1, +7.3] | 67% |
| | 2.60-3.00 | 64 | 64/64 | 85.9% | 70.3% (58–80) | +0.37 [+0.33, +0.42] | +0.39 / +0.37 | +0.30 [+0.04, +0.53] | +1.1 [-7.9, +10.8] | 54% |
| | 3.00-3.40 | 64 | 64/64 | 48.4% | 59.4% (47–70) | −0.00 [-0.08, +0.07] | +0.01 / -0.02 | +0.01 [-0.14, +0.15] | −0.2 [-5.9, +5.6] | 40% |
| Lead −0.6 ms | 1.80-2.20 | 22 | 22/22 | 100.0% | 50.0% (31–69) | +1.13 [+0.86, +1.34] | +1.21 / +0.84 | +0.45 [+0.38, +0.74] | +20.5 [+12.0, +26.7] | 29% |
| | 2.20-2.60 | 63 | 63/63 | 100.0% | 85.7% (75–92) | +0.70 [+0.63, +0.78] | +0.79 / +0.67 | +0.53 [+0.43, +0.62] | +5.9 [+2.6, +9.4] | 73% |
| | 2.60-3.00 | 64 | 64/64 | 90.6% | 70.3% (58–80) | +0.45 [+0.40, +0.53] | +0.47 / +0.45 | +0.28 [-0.03, +0.53] | +5.2 [-4.7, +16.5] | 52% |
| | 3.00-3.40 | 64 | 64/64 | 64.1% | 53.1% (41–65) | +0.14 [+0.01, +0.19] | +0.18 / +0.06 | +0.09 [-0.05, +0.22] | +0.5 [-5.1, +6.3] | 27% |
| Lead −0.8 ms | 1.80-2.20 | 22 | 22/22 | 100.0% | 63.6% (43–80) | +1.24 [+0.97, +1.55] | +1.38 / +0.93 | +0.46 [+0.38, +0.78] | +24.5 [+14.5, +31.6] | 43% |
| | 2.20-2.60 | 63 | 63/63 | 100.0% | 84.1% (73–91) | +0.77 [+0.69, +0.88] | +0.88 / +0.71 | +0.54 [+0.45, +0.63] | +8.5 [+5.0, +12.1] | 73% |
| | 2.60-3.00 | 64 | 64/64 | 92.2% | 62.5% (50–73) | +0.54 [+0.45, +0.60] | +0.55 / +0.54 | +0.43 [+0.22, +0.62] | +2.3 [-5.7, +11.0] | 39% |
| | 3.00-3.40 | 64 | 64/64 | 76.6% | 46.9% (35–59) | +0.18 [+0.08, +0.24] | +0.26 / +0.13 | +0.14 [+0.01, +0.27] | +1.6 [-3.9, +7.2] | 19% |
| Amp +20% | 1.80-2.20 | 22 | 22/22 | 100.0% | 27.3% (13–48) | +0.92 [+0.80, +1.13] | +1.03 / +0.66 | +0.37 [+0.32, +0.61] | +16.6 [+9.8, +21.0] | 0% |
| | 2.20-2.60 | 63 | 63/63 | 100.0% | 73.0% (61–82) | +0.64 [+0.59, +0.73] | +0.74 / +0.60 | +0.47 [+0.37, +0.55] | +6.1 [+3.3, +9.4] | 57% |
| | 2.60-3.00 | 64 | 64/64 | 93.8% | 78.1% (67–86) | +0.44 [+0.40, +0.48] | +0.47 / +0.41 | +0.41 [+0.27, +0.55] | +0.1 [-5.5, +5.8] | 67% |
| | 3.00-3.40 | 64 | 64/64 | 81.2% | 62.5% (50–73) | +0.13 [+0.06, +0.19] | +0.16 / +0.08 | +0.11 [-0.01, +0.24] | +0.6 [-4.4, +5.5] | 43% |
| Combo −0.4/+15% | 1.80-2.20 | 22 | 22/22 | 100.0% | 31.8% (16–53) | +1.16 [+0.97, +1.46] | +1.25 / +0.83 | +0.42 [+0.35, +0.68] | +22.0 [+13.8, +28.2] | 0% |
| | 2.20-2.60 | 63 | 63/63 | 100.0% | 79.4% (68–88) | +0.74 [+0.68, +0.87] | +0.87 / +0.68 | +0.51 [+0.43, +0.59] | +9.2 [+6.2, +12.3] | 60% |
| | 2.60-3.00 | 64 | 64/64 | 96.9% | 76.6% (65–85) | +0.53 [+0.47, +0.62] | +0.59 / +0.52 | +0.44 [+0.30, +0.57] | +3.5 [-2.3, +9.2] | 61% |
| | 3.00-3.40 | 64 | 64/64 | 95.3% | 56.2% (44–68) | +0.26 [+0.20, +0.32] | +0.34 / +0.23 | +0.20 [+0.09, +0.30] | +2.9 [-1.8, +7.8] | 32% |

### References


[1] Cynthia M. Chai, Carmen M. Morrow, Dhyey D. Parikh, Catherine R. Von Reyn, Anthony Leonardo, and Gwyneth M. Card. Shorter-duration escapes driven by *Drosophila* giant interneurons promote survival during predation. *Proceedings of the Royal Society B: Biological Sciences*, 292(2047):20241724, 2025. doi: 10.1098/rspb.2024.1724.

[2] Cynthia M. Chai, Carmen M. Morrow, Dhyey D. Parikh, Catherine R. Von Reyn, Anthony Leonardo, and Gwyneth M. Card. `gmcard/Chai_et_al_2025_ProcB`: Chai_et_al_2025_ProcB (v1.0.0), 2025. URL https://doi.org/10.5281/zenodo.15137407.

[3] Gwyneth Card and Michael H. Dickinson. Visually mediated motor planning in the escape response of *Drosophila*. *Current Biology*, 18(17):1300–1307, 2008. doi: 10.1016/j.cub.2008.07.094.
